# Sparse variable selection unlocks machine learning for high-dimensional genomic data

**DOI:** 10.64898/2026.12.23.776461

**Authors:** Kevin Kögler, Jakub Bajzik, Samet Oymak, Matthew R. Robinson, Marco Mondelli

## Abstract

Despite success elsewhere in biology, it remains challenging to demonstrate the predictive advantage of deep learning over linear models on high-dimensional genomic data. Here, we show that the limiting factor is the selection and representation of the input features. In a two-stage pipeline, a fast Bayesian linear model fitted jointly to genome-wide markers localizes trait-associated regions, which are then re-expanded to one-hot-encoded full marker density and made available to any downstream learner. We show that across 2,922 plasma proteins in 39,125 UK Biobank participants, this reduces input dimensionality over 1,100×, with our selected regions replicating across cohorts and assay platforms in a previously considered set of proteins. The same linear model applied to the selected features already improves relative performance by 6.9% over a recent deep learning baseline. Furthermore, the vast dimensionality reduction unlocks the use of machine learning methods: gradient-boosted trees (XGBoost) and an open-weight tabular foundation model (NVIDIA Kumo Tabular) respectively, which then improve performance by 13.6% and 21.0%. In summary, we present a general way of applying machine learning to high-dimensional omics data through a step of sparse variable selection.

## Introduction

Deep learning (DL) has driven transformative advances in image analysis, natural language processing and protein structure prediction, prompting efforts to apply it broadly across biology. On high-dimensional, individual-level genomics data, however, there is limited evidence for performance gains. In polygenic prediction, neural networks trained on genome-wide genotypes have generally not outperformed well-tuned linear models [1–3], with recent work showing improvements primarily at million-sample scale (something possible purely on privately held data and unachievable on current large public cohorts, like the UK Biobank) and at only a very limited number of variants (*<* 150,000) [4]. Sequence-based models that predict expression well across genes explain little of the variation in expression between individuals, and often predict the wrong direction of variant effects [5, 6]. Foundation models of single-cell transcriptomes do not outperform deliberately simple linear baselines for predicting perturbation effects [7] and under-perform against simpler methods when used without fine-tuning [8]. More broadly, tree ensembles remain commonly used within genomics [9, 10], still outperforming deep architectures on tabular prediction tasks [11]. In addition, tabular foundation models, which are routinely used as off-the-shelf predictors for tabular tasks, have not been broadly applied in genomics, and one recent example highlights their limited performance on real genotype-phenotype data [12].

Therefore, DL appears to add little to high-dimensional genomic data analyses. Potential explanations include that the relevant biology is close to additive, that current models are ill-suited, or that genomic data fall in an extreme high-dimensional regime: variants outnumber individuals by two to three orders of magnitude, signals are sparse, measurements are noisy, and neighboring features are strongly correlated through linkage disequilibrium (LD). A flexible model given genome-wide input must simultaneously find the few informative features and learn their functional form, which at biobank sample sizes leads to overfitting and prohibitive computational cost. Inputs are consequently reduced before modeling, typically by LD pruning or by filtering on marginal association statistics, and genotypes are encoded in a fixed form, most often as allele dosages. Both choices can by themselves create or conceal differences between DL and linear models. First, selection can remove a causal variant and leave only markers that tag it imperfectly. A flexible model can then partly reconstruct the variant’s additive effect from combinations of these markers, generating apparent (“phantom”) dominance and epistasis that disappear once the causal variant is included [13–16]. Second, the encoding of genotypes shapes how genetic variance is partitioned into additive and non-additive components [17–19]. Under dosage encoding, much non-additive gene action is absorbed into the additive component, so a linear model can capture most of the genetic variance even when gene action is not additive [19]. Thus, negative findings (DL is no better than a linear model) and positive ones (DL is better, interpreted previously as implying non-additive biology) can both reflect how the data were selected and encoded, rather than the quality of the model or the underlying biology.

Recently obtained plasma protein abundance data at biobank scale offers a unique opportunity to determine how DL can utilize high-dimensional genomic data. Protein levels improve risk prediction for many common and rare diseases [20], and thousands of protein quantitative trait loci (pQTLs), many of large effect, have been mapped [21–24]. These variants serve as instruments in Mendelian randomization and colocalization to prioritize causal proteins and drug targets [25, 26], and drug mechanisms with human genetic support are substantially more likely to succeed in clinical development [27]. Additionally, the creation of genetic predictors of plasma protein abundance facilitates a range of downstream analyses in cohorts without proteomic data [28, 29].

Here, we show that sparse variable selection from a scalable, joint linear model unlocks the gains available from flexible deep learning models in high-dimensional genomics, and that these gains are general across model classes. We implement this principle as a two-stage pipeline (Fig. 1). In Stage 1, a fast Bayesian linear model is fitted jointly to 887,060 markers using genomic vector approximate message passing (gVAMP) [30], a member of a family of algorithms whose performance can be characterized exactly in high dimensions and which are Bayes-optimal in well-defined regimes [31–34]. We extend this approach with a local block singular value decomposition that stabilizes inference on dense, highly correlated data. Because each variant’s effect is estimated conditionally on all others, the selected gene and intergenic regions capture conditionally informative signal rather than redundant tags of the same locus. In Stage 2, only these regions are re-expanded to a full density of 8,430,446 imputed variants, and each variant is one-hot encoded by genotype class, which captures arbitrary within-locus effects while keeping the linear predictor interpretable at the level of individual variants. This representation, about 1,100-fold smaller than the dense panel, is passed without further engineering both to gVAMP and to gradient-boosted trees (XGBoost [35]). As a second non-linear method we consider an open-weight tabular foundation model (NVIDIA Kumo Tabular [36]) which receives the 1,024 selected variants ranked highest by gVAMP in Stage 2 with additive encoding. Neither non-linear learner is practical on millions of correlated genotypes and we show that an appropriate data reduction through joint selection brings high-dimensional genomic data within their reach.

**Fig. 1.**
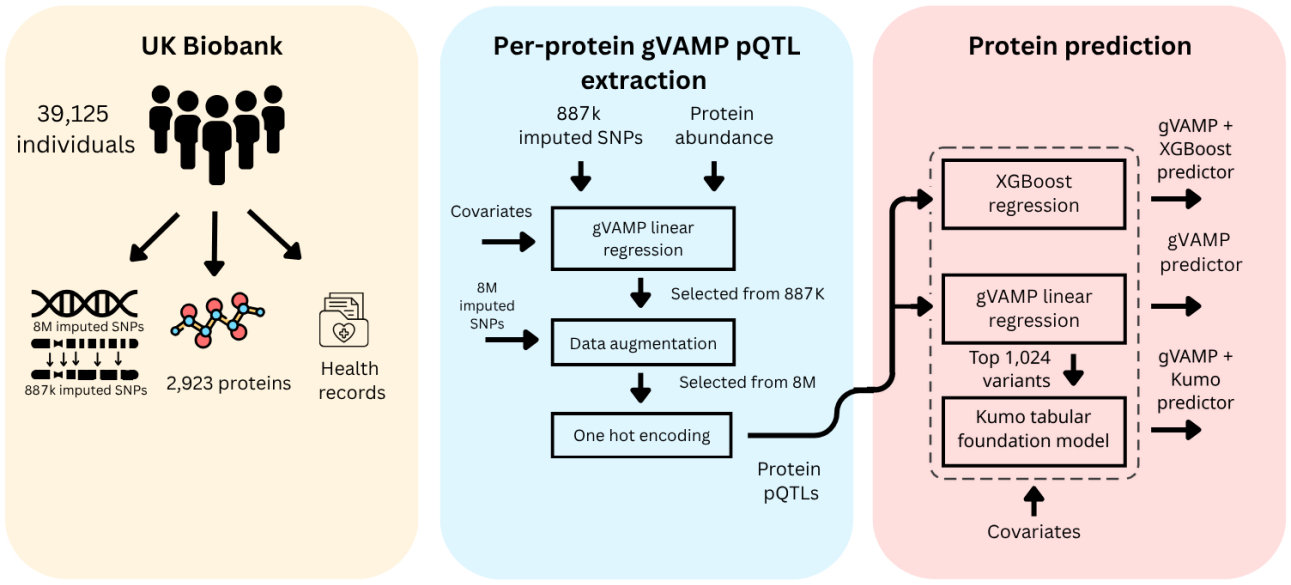
Overview of the two-stage pipeline for protein abundance prediction. We use genotypes, plasma protein measurements and covariates for 39,125 UK Biobank participants. For each protein, Stage 1 learns a linear regressor with gVAMP on the reduced panel of 887,060 SNPs and uses the regressor coefficients to select protein-associated genomic regions. Stage 2 maps these regions to the dense panel of 8,430,446 SNPs and one-hot encodes the genotypes. The selected features are then used independently by gVAMP and XGBoost, and the 1,024 top-ranked variants by the tabular foundation model, with covariates included in all three models.

Applying this pipeline to 39,125 UK Biobank participants with measurements of 2,922 plasma proteins [23, 37], we find that XGBoost and the tabular foundation model improve relative out-of-sample prediction respectively by 13.6% and 21.0% over a recently proposed DL approach [38], yielding better performance for 66.6% and 75.2% of the total number of proteins. No retraining or fine-tuning of the tabular foundation model is required, so that this step takes less than two minutes per protein on a single GPU. Even the linear model alone, given the selected features, exceeds published deep-learning estimates by 6.9% [38]. For 34 proteins with a previously reported DL advantage [38], we show that most of this advantage reflects genotype encoding and marker density rather than model non-linearity.

These results identify the selection and representation of the data as the main factor limiting machine learning models on high-dimensional genomic data. A fast joint linear model converts a problem with millions of correlated features into one with thousands, at a fraction of the compute, at which point improvements in learning algorithms translate directly into better prediction, and successive generations of models, from tree ensembles to tabular foundation models, can be adopted without redesigning the pipeline. The same linear model provides an interpretable, variant-level reference against which non-linear gains can be measured, and retains effect estimates at the level of individual variants—the level at which fine-mapping, colocalization and Mendelian randomization are applied [39–42]. Because the two-stage design is not specific to genotypes or to proteins, and gVAMP already scales to whole-genome sequence data [30] and extends to time-to-event outcomes [43], the design likely applies wherever features vastly outnumber samples and are strongly correlated, from sequence variants to gene expression, DNA methylation and metabolite levels.

## Results

### Unlocking machine learning in high-dimensional genomic data

We analyze 39,125 UK Biobank Pharma Proteomics Project participants with imputed genotypes and Olink measurements of 2,922 plasma proteins [23, 37], split into 35,125 training, 2,000 validation and 2,000 test participants. For each protein, a two-stage pipeline reduces the genome to a small set of informative regions before any non-linear model is fitted (Fig. 1; Supplementary Fig. S1). In Stage 1, genomic vector approximate message passing (gVAMP) fits a joint Bayesian linear model to 887,060 variants of a reduced panel (one variant retained per set with LD *r*^2^ ≥ 0.5 within 1 Mb) with additive encoding, and we select the GENCODE protein-coding gene windows and intergenic intervals that contain the largest effects until they cover 0.1% or 0.01% of these variants, choosing the variant percentage on validation data. In Stage 2, the selected regions are re-expanded to all variants of an 8,430,446-variant dense panel, and each variant is one-hot encoded as three genotype-class indicators. This encoding allows additive, dominant, recessive and overdominant effects at each locus while keeping a linear predictor interpretable at the level of individual genotype classes. To fit gVAMP stably on dense, correlated variants, we extend it with a local block singular value decomposition (Methods). Stage 2 retains a median of 7,541 variants per protein, a 1,100-fold reduction in the number of variants relative to the dense panel. The selected features are passed without further engineering to gVAMP and to gradient-boosted trees (XGBoost [35]), and the 1,024 variants ranked highest by gVAMP are passed to a pretrained tabular foundation model (NVIDIA Kumo Tabular [36]), which is used without fine-tuning. All models include the same covariates. Iterations and hyperparameters are chosen on validation data, and all *R*^2^ values are on held-out test participants.

Throughout, we reference our results to a deep learning (DL) approach of Sigurdsson et al. [38], which was tuned extensively on the same data and, like most genome-wide DL analyses, only considered a reduced marker set. In our framework, marker density is part of what is evaluated rather than a neutral setting, because sparse variable selection in Stage 1 is what makes the dense panel tractable for every downstream learner. We therefore first compare our results to the published DL estimates, which measures the gain of the framework as a whole over the analysis as it was performed. We then decompose this gain into genotype encoding, marker density and model class, and finally refit the DL approach on our partitions and the dense panel, so that all learners are compared on the same partitions and marker panel.

### Sparse variable selection lets off-the-shelf machine learning methods outperform a deep learning baseline

Across the 2,922 proteins with published DL estimates (see Methods), all three learners exceed the published mean test *R*^2^ of 0.095 when given the selected features: gVAMP reaches 0.102, XGBoost 0.108 and Kumo 0.115, relative increases of 6.9%, 13.6% and 21.0% (Fig. 2b; Supplementary Figs S2 and S3; Methods). The tabular foundation model Kumo achieves a higher test *R*^2^ than DL for 2,197 proteins (75.2%), XGBoost for 1,945 (66.6%) and gVAMP for 1,625 (55.6%). Among the 923 proteins with DL *R*^2^ ≥ 0.1, for which differences are less dominated by noise, Kumo and XGBoost are higher for 76.7% and 69.9%. Even the linear model used for selection thus exceeds the published DL analysis once it is applied to its own selected, one-hot-encoded features.

**Fig. 2.**
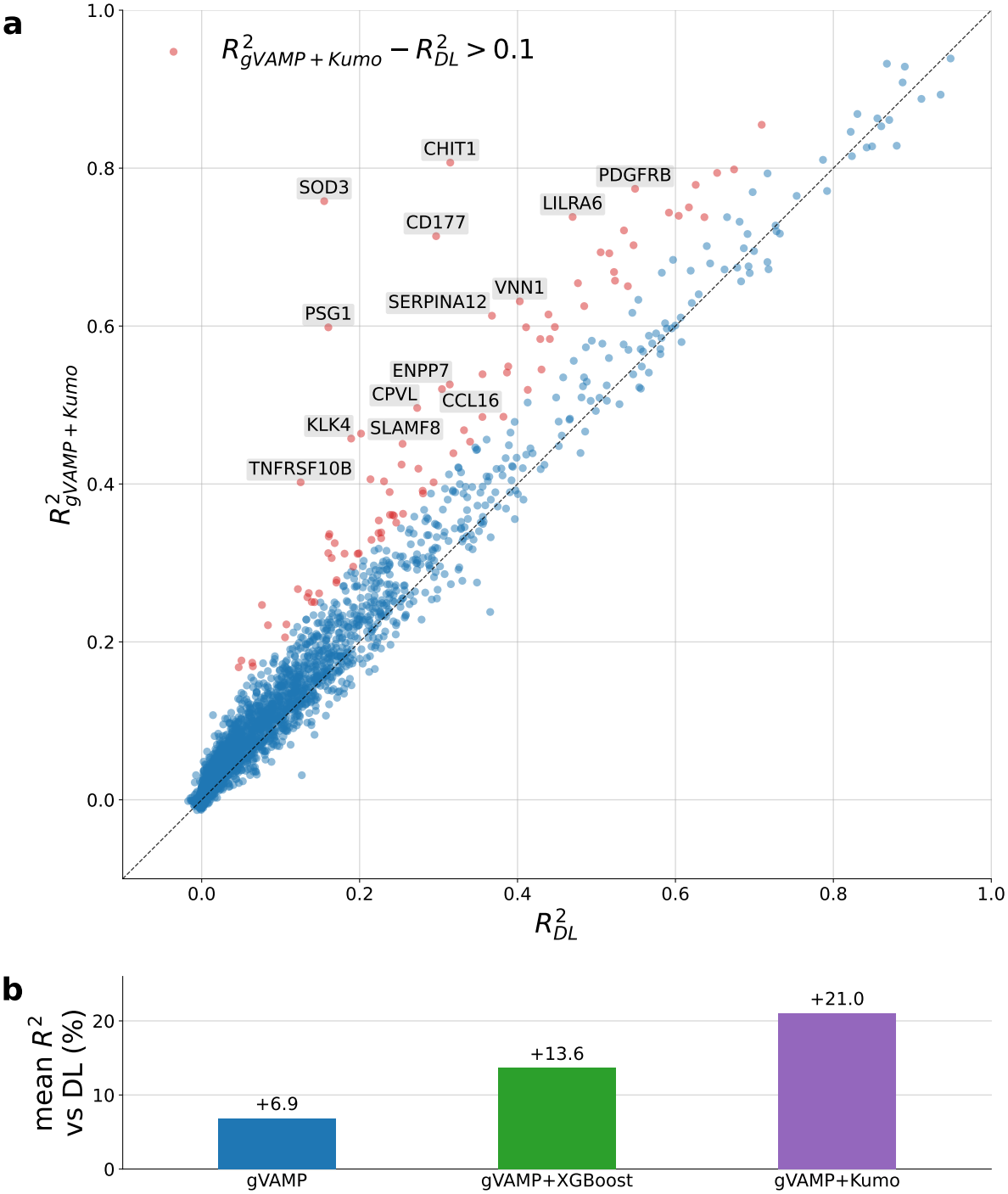
Out-of-sample prediction performance for 2,922 proteins. **a**, We compare the test *R*^2^ of the DL approach in [38] with the tabular foundation model run on the features obtained via our two-stage pipeline, which exhibits a 21.0% relative increase in mean test *R*^2^. Proteins for which our pipeline exceeds the DL approach by more than 0.1 are shown in red, while protein-coding gene names are labeled when the difference exceeds 0.2. **b**, Relative difference in mean test *R*^2^ to the DL approach, in percent, for gVAMP, XGBoost and the tabular foundation model. The mean test *R*^2^ is 0.0951 for DL, 0.1017 for gVAMP, 0.1081 for XGBoost and 0.1151 for the tabular foundation model. Negative test *R*^2^ values indicate prediction worse than the constant test-set-mean baseline.

Prediction accuracy gains are large for several individual proteins. Among the 516 proteins with a Kumo test *R*^2^ of at least 0.2, their 95% confidence interval lies entirely above that of the published DL estimate for 141 and entirely below it for three. Differences larger than 0.1 favor Kumo for 90 proteins (larger than 0.2 for 14; Supplementary Table S1) and XGBoost for 56, against a single protein favoring DL in each comparison (Fig. 2a). Test *R*^2^ more than doubles for several proteins, including extracellular superoxide dismutase (*SOD3* ; 0.76 for Kumo and 0.74 for XGBoost, against 0.16 for DL), *CHIT1* (0.81 and 0.78 against 0.31), *PSG1* (0.60 and 0.41 against 0.16) and *CD177* (0.71 and 0.57 against 0.30). We additionally compare the proposed variable selection procedure based on gVAMP with selection by marginal association (Methods). We run both Kumo and XGBoost on the same 1,024 SNPs, obtained via either gVAMP or marginal selection. Across all proteins, the gVAMP selection leads to an average improvement in the mean test *R*^2^ over marginal selection of 4.9% for Kumo and 1.2% for XGBoost. As differences between selections are dominated by noise for proteins with little genetic signal, we next focus on the 516 proteins on which Kumo achieves *R*^2^ ≥ 0.2. On this set, we observe an improvement of 2.5% (from 0.372 to 0.382) and 1.5% (from 0.362 to 0.368) in mean test *R*^2^ respectively for Kumo and XGBoost, and of 1.7% and 2.1% over a clumped version of marginal selection (Supplementary Fig. S4a). The gVAMP selection we propose improves test *R*^2^ over marginal selection for 78% and 72% of these proteins for Kumo and XGBoost respectively, and over clumped marginal selection for 75% and 82% (Supplementary Figs S4b–c).

Several proteins with large gains are measured clinically, and we hypothesize that their levels may depend strongly on germline variation other than single-nucleotide variants. Chitotriosidase (*CHIT1*) is a biomarker for Gaucher disease whose interpretation requires genotyping, because a common 24-bp duplication in *CHIT1* abolishes enzyme activity in homozygotes [44, 45], and it has also been associated with nonalcoholic fatty liver disease, atherosclerosis and juvenile idiopathic arthritis [46]. Basal serum tryptase (*TPSAB1* ; test *R*^2^ of 0.74 for Kumo against 0.60 for DL) is a minor diagnostic criterion for systemic mastocytosis that must be interpreted against *TPSAB1* copy number [47], and lipoprotein(a) (*LPA*; 0.58 against 0.43) is a genetically determined cardiovascular risk factor for which universal testing is now recommended [48]. We return below to why loci of this kind favor non-linear learners within SNP data.

### The role of genotype encoding and marker density

Reported advantages of DL over linear models are usually measured against an additive model fitted to a subset of markers, and can therefore arise from how genotypes are encoded, how densely variants are sampled or whether the model is non-linear. To separate these factors, we study the 34 proteins for which Sigurdsson et al. [38] reported both a DL advantage over penalized linear regression and a substantial genetic component (DL test *R*^2^ ≥ 0.2, with covariates explaining less than half of this). Because these proteins were chosen for their published DL advantage, we compare with the published estimates and ask whether they fall within the distribution of our estimates over five random train–validation–test partitions. Starting from the Stage 1 selection, we change one factor at a time: the genotype encoding (additive or one-hot), the marker density (reduced or dense panel) and the model (Fig. 3; Supplementary Fig. S5).

**Fig. 3.**
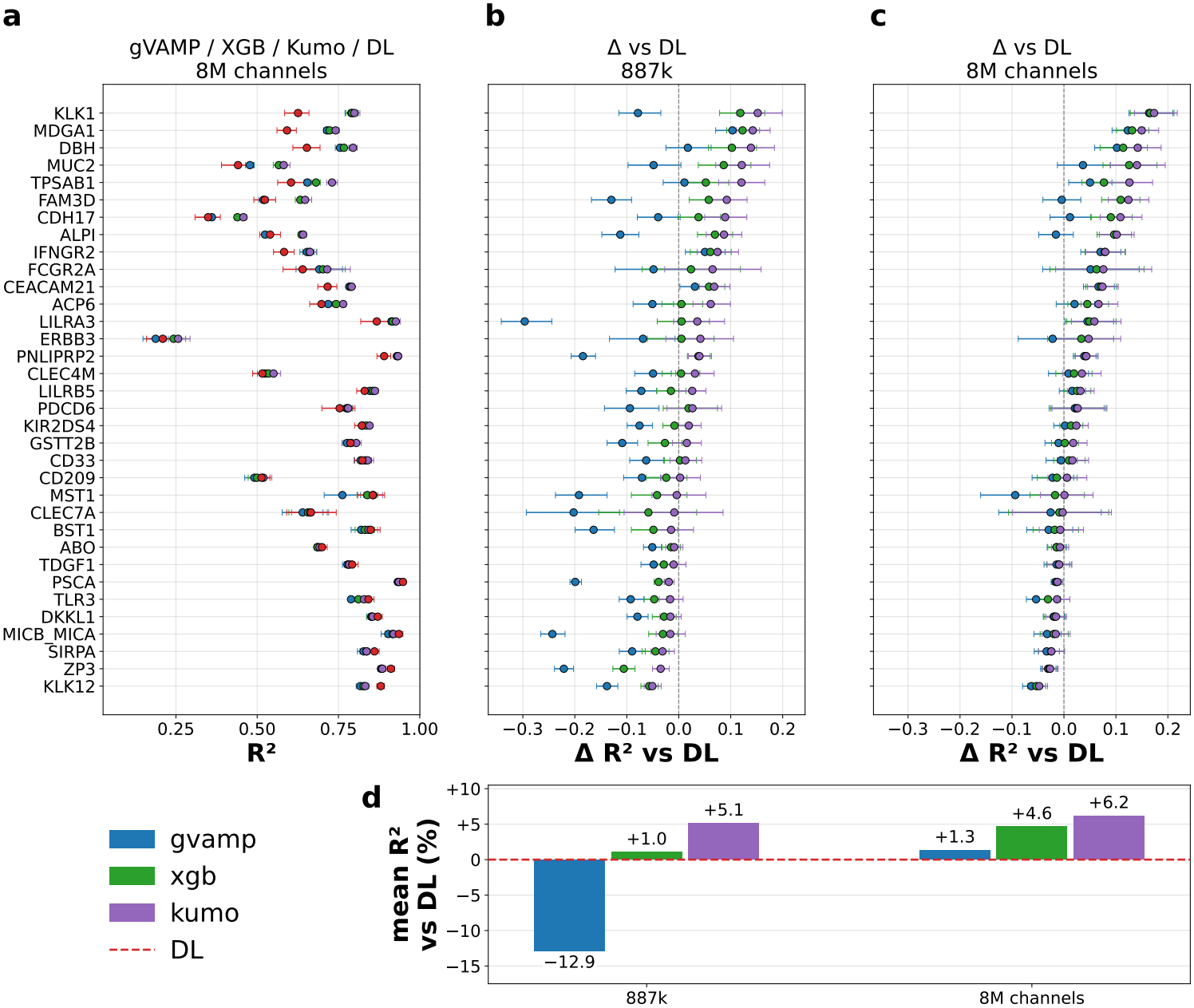
Held-out prediction for 34 proteins with a substantial genetic component. We report the prediction *R*^2^ on the held-out test set, and compare it to the DL approach from [38]. **a**, Absolute test *R*^2^ for gVAMP running on one-hot encoded features from the dense genetic panel in Stage 2 (blue, mean *R*^2^ = 0.718), XGBoost running on one-hot encoded features from the dense genetic panel in Stage 2 (green, mean *R*^2^ = 0.741), the tabular foundation model running on the 1,024 top-ranked variants from the dense genetic panel in Stage 2 (purple, mean *R*^2^ = 0.752), and the deep-learning results of [38] (red, mean *R*^2^ = 0.708). **b**, Comparison between DL and gVAMP/XGBoost/Kumo *R*^2^ on the reduced 887,060-SNP panel without one-hot encoding. **c**, Comparison between DL and gVAMP/XGBoost/Kumo *R*^2^ on the dense 8,430,446-SNP panel after one-hot encoding. In all panels, the tabular foundation model uses additive encoding. **d**, Relative difference in mean test *R*^2^ to the DL approach (dashed line), in percent. On the reduced panel, the mean test *R*^2^ is 0.617 for gVAMP, 0.716 for XGBoost and 0.745 for the tabular foundation model. Overall, the performance gap of gVAMP relative to the DL approach is largely reduced by moving from additive to one-hot encoding (Supplementary Fig. S5), and gVAMP yields better performance on the dense genetic panel. XGBoost improves over the DL baseline in the reduced and dense panel. The tabular foundation model improves over the DL baseline and XGBoost in both settings. For our models, error bars are based on five splits using 95% *t*-intervals; DL intervals are the reported bootstrap percentiles. Difference intervals use the independence approximation described in Methods.

With additive encoding on the selected regions of the reduced panel, gVAMP reaches a mean test *R*^2^ of 0.617, 12.9% below the published DL estimates (0.708), reproducing the reported gap (Fig. 3b). This baseline is close to the genome-wide linear model of Sigurdsson et al. for the same proteins (mean *R*^2^ = 0.601). Changing only the encoding to one-hot raises gVAMP to 0.680, closing about 70% of the gap. Re-expanding the selected regions to the dense panel raises it to 0.718, above the published DL estimates on average and for 16 of the 34 proteins (Fig. 3c). Of the total gain of 0.10 in mean test *R*^2^, 0.062 comes from the encoding and 0.038 from marker density.

The non-linear learners respond differently. One-hot encoding leaves XGBoost unchanged (0.716 with either encoding), because trees can split allele dosage at any threshold and so represent within-locus non-additivity even under additive encoding (Table 1a). Sigurdsson et al. [38] observed the same asymmetry on the 128 variants with the highest DL attribution, where one-hot encoding raised their linear model from 0.581 to 0.651 but left XGBoost unchanged (0.700 and 0.699). Marker density, in contrast, improves gVAMP and XGBoost by similar amounts (0.038 and 0.026, with XGBoost reaching 0.741; Table 1a), consistent with the dense panel containing causal variants that the reduced panel tags imperfectly. The tabular foundation model, which receives its 1,024 variants with additive encoding in all settings, already reaches 0.745 on the reduced panel and 0.752 on the dense panel, exceeding the published DL estimates for 23 of the 34 proteins and both gVAMP and XGBoost for all 34 (Table 1a). Most of the reported DL advantage on these proteins therefore reflects within-locus non-additivity on the measured scale and incomplete tagging by the pruned panel, both of which the linear gVAMP model captures once given one-hot encoding and the dense panel. Within-locus non-additivity is also seen directly in the data: for many of the selected variants, the mean protein level of heterozygotes does not lie midway between those of the two homozygotes (Supplementary Fig. S6).

**Table 1.** Mean test *R*^2^ for the 34 proteins with a published deep learning advantage.

| **a** Genotype encoding and marker density; 34 proteins (published DL: 0.708) |  |  |  |
| Model | Reduced panel, additive | Reduced panel, one-hot | Dense panel, one-hot |
|---|---|---|---|
| gVAMP | 0.617 (0.003) | 0.680 (0.004) | 0.718 (0.004) |
| XGBoost | 0.716 (0.003) | 0.716 (0.003) | 0.741 (0.004) |
| Kumo<sup>1</sup> | 0.745 (0.004) | 0.745 (0.004) | 0.752 (0.004) |
| **b** Refitted on the same splits and dense panel; 33 proteins<sup>2</sup> (published DL: 0.702) |  |  |  |
| Model | Mean test *R*<sup>2</sup> | Paired difference to refitted DL | Paired interval above / below zero |
| DL, own marginal filter | 0.736 (0.004) | reference | – |
| DL, 1,024 gVAMP-ranked variants | 0.737 (0.004) | +0.0004 (0.0006) | 1 / 2 |
| gVAMP | 0.712 (0.004) | −0.024 (0.001) | 0 / 23 |
| XGBoost | 0.736 (0.004) | −0.0001 (0.0006) | 8 / 5 |
| Kumo | 0.747 (0.003) | +0.011 (0.002) | 28 / 0 |

Values are means over five train–validation–test splits, with the standard deviation of this mean over the five splits in parentheses. All settings use the Stage 1 selection, with the variant percentage chosen on validation data in each setting for gVAMP and XGBoost. Differences and intervals are computed per split (Supplementary Fig. S8).
<sup>1</sup>Kumo receives the 1,024 variants ranked highest by gVAMP, always with additive encoding; its columns in **a** differ only in the gVAMP fit that ranks the variants.
<sup>2</sup>*MICB/MICA* is excluded because DL with its own filter did not finish within 10 hours.

### The tabular foundation model outperforms other methods

Refitting the DL approach of [38] on the dense panel gives it the marker density that our selection makes available, and so mixes our data choice into the comparison of models; we nevertheless refit it on our five partitions to compare all learners paired by split on the same data (Supplementary Figs S7 and S8). On the reduced panel (first partition only), the refitted DL approach reproduces the published estimates (mean test *R*^2^ of 0.708 against the published baseline giving 0.702 over 33 proteins), showing no sign that selecting these proteins for their published DL advantage inflates those estimates (Table 1b). On the dense panel, it reaches 0.736, so DL also benefits from the marker density that the published analysis did not use. On the same 33 proteins and partitions, gVAMP reaches 0.712, XGBoost 0.736 and the tabular foundation model 0.747. Against refitted DL, gVAMP was therefore 3.2% lower and XGBoost on par, whereas the tabular foundation model was 1.5% higher, with a higher *R*^2^ for 32 of the 33 proteins and a paired interval above zero for 28 and below zero for none. Given exactly the same 1,024 variants, the tabular foundation model exceeds the DL network by 0.010 on average, with a higher *R*^2^ for 33 of the 34 proteins (interval above zero for 31).

Sparse variable selection also makes deep learning itself practical at full marker density. For the 34 proteins analyzed in detail above, we retrain the DL approach of Sigurdsson et al. [38] on the dense panel, either with its own marginal association filter or on the 1,024 variants ranked highest by gVAMP (Supplementary Fig. S7). Both inputs give similar accuracy for the DL approach at the proteins where DL was shown to have a significant advantage (mean test *R*^2^ of 0.736 and 0.737 over 33 proteins respectively). The marginal filter, however, passes a median of 4,204 variants per protein at *p <* 10^−4^ (interquartile range 3,295–5,339) and of 2,856 at *p <* 10^−5^ (2,086–3,493), and up to about 35,000 variants of the MHC region for *MICB* /*MICA*, for which training does not finish within 10 hours on 24 CPUs. With its own selection, the DL approach takes about 305 CPU-hours per protein, against about 42 on the gVAMP-selected variants, of which about 15 are for the gVAMP pipeline that selects them (Supplementary Fig. S9). Part of this difference reflects averaging three networks rather than ten (ten being the prescription in [38]). In contrast, our proposed two-stage pipeline takes roughly 15 CPU-hours per protein (Supplementary Fig. S9). It is also possible to improve the runtime of gVAMP at the cost of a very slight loss in performance: with 2 and 10 iterations in the two gVAMP stages instead of 10 and 30, the mean test *R*^2^ is 0.3% lower at about a third of the compute (Supplementary Fig. S10). The tabular foundation model requires no training at all and predicts each protein from the same 1,024 variants in about 1.5 minutes on one GPU, and this would not be feasible without performing a first step of sparse variable selection. In fact, a fast joint linear model turns millions of correlated features into about a thousand, at which point established and newer non-linear learners can be applied directly, with negligible additional cost for XGBoost and the tabular foundation model.

### Remaining non-linear gains concentrate at specific loci

We find that among the 516 proteins with a Kumo test *R*^2^ of at least 0.2, the 95% confidence interval of the tabular foundation model lies above the point estimate of XGBoost for 29 proteins and above that of gVAMP for 86 (Methods). The largest gains over XGBoost are for *PSG1* (0.60 against 0.41), *LAIR2* (0.69 against 0.55), *CD177* (0.71 against 0.57) and *OLFM4* (0.45 against 0.33). Several of the 29 proteins are encoded in regions with common copy-number or structural variation, including the KIR cluster (*KIR2DL2, KIR2DL3* and *KIR3DL1*), the leukocyte receptor complex (*LILRA6* and *LAIR2*), *FCGR3B, LPA, CR1, CFHR4, TPSAB1* and *PSG1*. At such loci, the causal alleles may not be single-nucleotide variants and may be tagged only by combinations of nearby SNPs, which a non-linear model can exploit.

The proteins for which the tabular foundation model exceeds gVAMP point to two further sources of non-linear signal. First, they include reproductive hormones and genetic sex- and age-specific proteins, such as *FSHB, CGA, PAEP* and *TEX101*, for which the published DL estimates are as high as those of the tabular foundation model; for these, the gain likely reflects non-additive effects of sex and age, which gVAMP models only as additive covariates. Second, they include proteins whose selected regions are dominated by trans loci at *ABO* and *FUT2*, such as *FAM3D, ALPI, MUC2* and *CDH17* (Fig. 4), which XGBoost captures almost as well. These are the same four proteins for which Sigurdsson et al. [38] found that a gap of 0.07– 0.11 between XGBoost and a one-hot-encoded linear model persisted. In contrast, for *PNLIPRP2, KLK1, DBH* and *TPSAB1*, the gap in their analysis (0.10–0.15) falls below 0.03 between XGBoost and gVAMP on the dense panel, and over the 34 proteins, the mean difference between XGBoost and the linear model is 0.047 in their analysis and 0.023 in ours. The non-linear signal that remains after one-hot encoding and dense remapping is thus concentrated at specific loci, and is compatible with, but does not by itself establish, interactions involving the *ABO* and *FUT2* glycosyltransferases, which we discuss in more detail below.

**Fig. 4.**
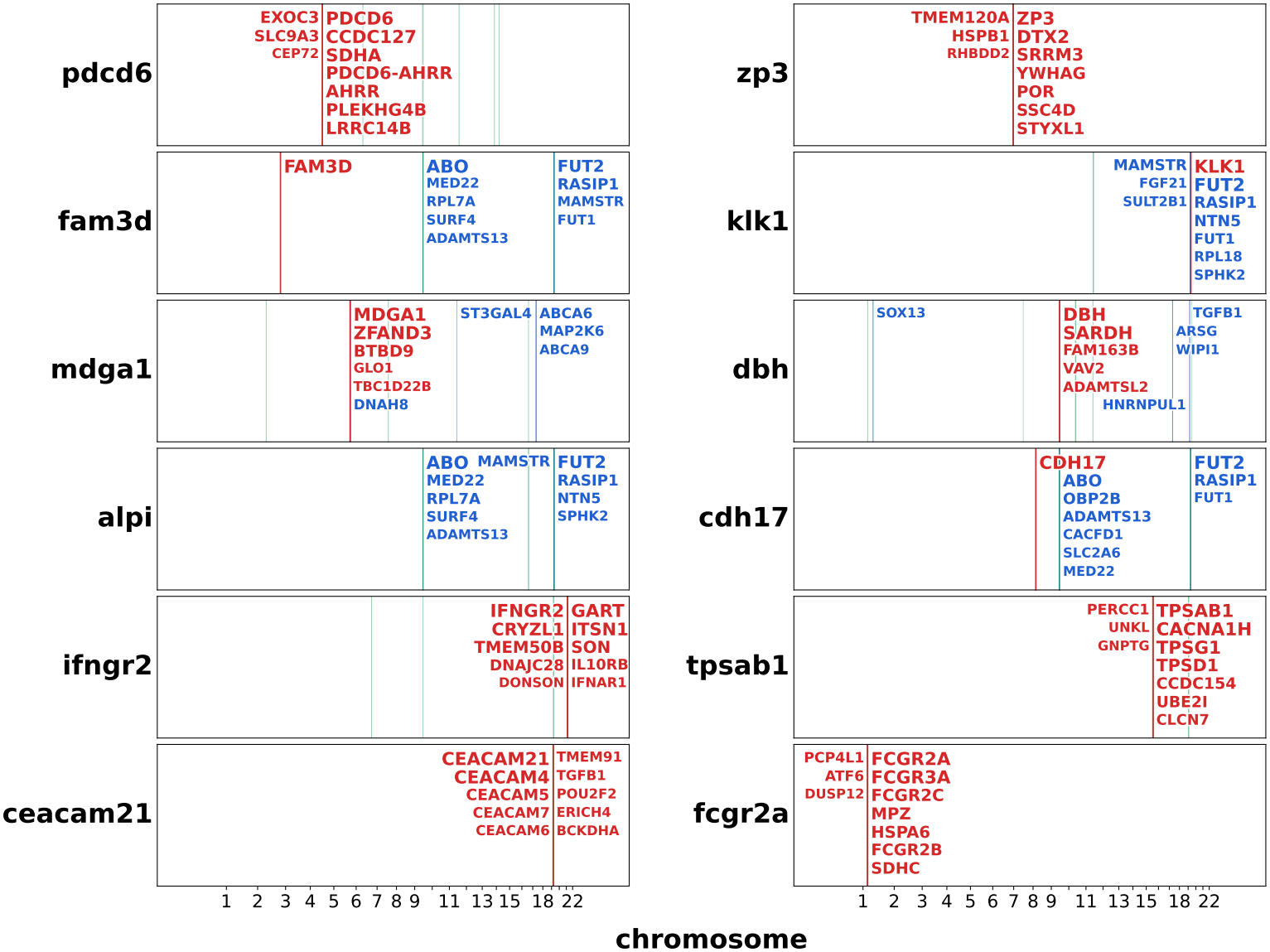
Genome-wide selected-region profiles for a subset of the 34 protein panel. Chromosomes are shown on the x-axis. Vertical lines correspond to selected regions; red labels indicate cis coding regions, blue labels trans coding regions, and green lines intergenic regions. For example, *PDCD6* and *ZP3* are comparatively cis-dominated, whereas *FAM3D* contains several prominent trans regions in addition to the target-gene region. *KLK1* is a borderline case, with most regions falling outside the cis-window, while still being close on the same chromosome.

### Selected regions separate cis-acting and pleiotropic trans-acting signals

Because Stage 1 fits all variants jointly, the selected regions can be used to identify genomic regions which underlie each protein’s predictive signal across the genome (Fig. 4; remaining proteins in Supplementary Fig. S11). For most of the 34 proteins where DL was shown previously to have an advantage, this signal is local: an XGBoost model trained only on cis regions (within 1 Mb of the transcription start site) recovers more than 90% of the full model’s *R*^2^ for 27 proteins (Supplementary Fig. S12), and proteins such as *PDCD6* and *ZP3* are dominated by a few sharply localized regions around the encoding gene. For the remaining seven (*ALPI, CD209, CDH17, CLEC4M, FAM3D, KLK1* and *MUC2*), a trans-only model accounts for most of the prediction; for *FAM3D*, trans-only *R*^2^ was 0.56, against 0.08 for cis-only and 0.63 for the full model. For all seven, the larger 0.1% selection variant percentage was chosen in most partitions.

Across the proteome, the median number of selected trans regions is 13, with 45% of proteins having 10–19 (Supplementary Fig. S13; counts for the 34 proteins in Supplementary Fig. S14). These counts describe the regions that jointly capture the signal at the 0.1% variant percentage, which we use here for all proteins. We choose a fixed variant percentage in this context, in order to make the analysis uniform across proteins (for prediction, 0.1% is chosen for 1,801 proteins).

The number of selected regions correlates moderately with test *R*^2^ (Pearson *R* = 0.53; Supplementary Fig. S15). Selecting 100 proteins from the 2,922 proteins that have gVAMP test *R*^2^ ≥ 0.05 and the lowest cis share (selected signal within 1 Mb of own gene) of the variance explained, we find that known biology explains about 40% of the trans associations (65 of 161 protein–locus pairs, which together cover 76 distinct genomic regions, see Methods; Supplementary Fig. S16a). This differs from a randomized baseline, where the same proteins are shuffled at random across the same regions, where about 26% of trans regions would find a database link (which is high because gene-rich regions link in some way to multiple proteins). We find that 17% of the identified regions in trans are present in the STRING database (text mining excluded, versus 4.7% in the randomized baseline), 16% have a shared Reactome pathway of 100 genes or fewer (5% in the randomized baseline) and 5.6% have an IntAct physical interaction (1.2% in the randomized baseline). The links we identify are mostly receptor–ligand pairs or protein partners, for example: PLAU–PLAUR, PROC–PROCR, FLT3LG–FLT3, KIR2DL3–HLA-C, EPHB4–EFNB2, TNFSF11 with its decoy receptor TNFRSF11B, ITGB7–ITGAE, MEP1A–MEP1B, and GRN with its clearance receptor SORT1. Among the 34 proteins previously reported, *MST1* and *MICB* /*MICA* have the most selected regions and lie in the gene-dense, high-LD 3p21.31 and MHC regions; proteome-wide, *LRPAP1, LILRB4* and *FABP9* have the most selected trans regions (Supplementary Fig. S17).

We find that trans regions shared by fewer than 10 proteins carry direct links far above chance (STRING 26% vs 1.5%; Supplementary Fig. S16b). However, the regions of *ABO, FUT2* and *ST3GAL4* that are shared across ≥ 100 of the 2,922 proteins do not show any evidence for direct links. Instead, these hotspot loci (top region shared by ≥ 100 proteins) share an enriched cell type with their protein more often than expected by chance (7 of 62 loci, 11.3% vs 3.9%, one-sided permutation *p* = 0.0045; Supplementary Fig. S16b). 36 of 39 proteins (92%) with a main locus at *ABO, FUT2* or *ST3GAL4* carry a UniProt glycosylation site, against 43 of 61 (70%) of the other proteins (Fisher’s exact test, odds ratio 5.0, P = 0.011), which suggests glycosylation in the cell that makes the protein, which databases generally lack in their records. For the pancreatic proteins (CUZD1, GP2, CELA3A), we hypothesize that the ABO-region signal may run through CEL, which sits in the same genomic region. ABO and FUT2 in particular, are regions that have been identified previously as the most pleiotropic in plasma proteomic studies [23] and for antibody-based assays, their relationship to proteins may also reflect epitope binding rather than abundance, making predictors that rely on such pleiotropic trans loci poorer protein-specific instruments for downstream tasks such as Mendelian randomization. For proteins with genomic regions associated in trans, but no known underlying biology, we highlight regions such as PYDC1 at GC, ERP44 at ITIH2 and CBLIF near MAN1A1 which have no database support, but may be hypotheses for future investigation.

### Replication of selected regions across independent cohorts and assay platforms

To further validate Stage 1 of our two-stage pipeline, we ask whether, for the 34 proteins, the selected regions are enriched for pQTLs reported in two independent resources: FinnGen, with both Olink (antibody-based, as in UK Biobank) and SomaScan (aptamer-based) measurements, and the Icelandic deCODE study (SomaScan). For each protein and *p*-value threshold, we compute the odds ratio (OR) for an external variant passing the threshold inside versus outside the selected regions (Fig. 5; Methods).

**Fig. 5.**
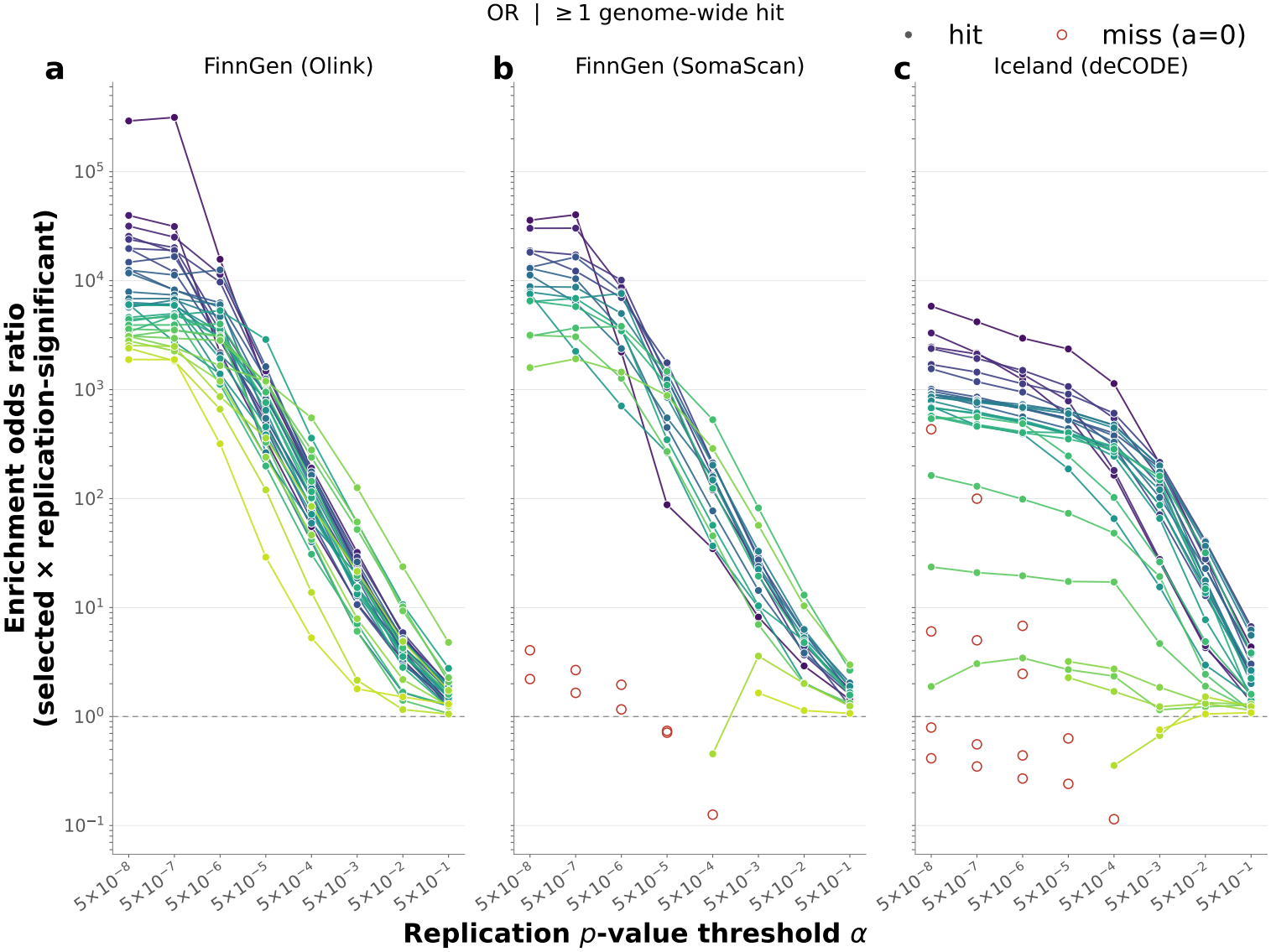
External pQTL enrichment odds of regions selected by gVAMP. Each colored curve represents one protein-resource pair, for FinnGen Olink (**a**), FinnGen SomaScan (**b**) and the Icelandic deCODE study (**c**). For an external *p*-value threshold *α*, variants are cross-classified by whether they satisfy *p < α* and whether their genomic position lies inside a selected interval; the vertical axis is the resulting 2 × 2 enrichment odds ratio on a logarithmic scale. Filled markers indicate that at least one threshold-passing external variant lies in a selected interval of the protein. Values above one indicate over-representation of external pQTL evidence in the selected regions. When no threshold-passing external variant lies in any selected interval, we denote the protein–resource pair as a miss (open red marker); the value plotted for a miss comes from the continuity correction alone and can exceed one. The horizontal dashed line is the null value one. We used the 0.1%-variant percentage selection tables for each protein.

At genome-wide significance (*p <* 5 × 10^−8^), the enrichment odds ratio of the selected regions for FinnGen Olink pQTLs exceeds 1,000 for all 32 proteins available in that resource (Fig. 5a). Despite the change of assay technology, the odds ratio also exceeds 1,000 for all but two of 17 proteins in FinnGen SomaScan (Fig. 5b). Enrichment is lower in deCODE, with odds ratios of about 500–3,000 for most proteins, and seven proteins (*CLEC4M, CLEC7A, DKKL1, IFNGR2, KIR2DS4, KLK12* and *LILRA3*) replicate weakly or not at all (Fig. 5c). Across resources, enrichment declines as the threshold is relaxed, as expected if the selected regions concentrate the strongest associations. The enrichment OR compares the odds of an external association inside and outside selected regions (see Methods) and these results suggest that our findings are genuine protein-associated regions.

## Discussion

Improving the accuracy with which plasma protein abundance can be predicted from genotype data is highly relevant for clinical and therapeutic studies, as well as downstream tasks in genetic epidemiology. Our proposed pipeline achieves a reduction in the number of variants of about 1,100× (median; inter-quartile range 900–5,700×) through an initial joint variable selection step (Stage 1). Here, we use gVAMP as it was previously shown to be an efficient approach that scales to tens of millions of genetic variants with good prediction performance [30], a result that we replicate here across 2,922 proteins. However, if other scalable models are created that efficiently perform variable selection, then these could also be used. Our proposal then makes off-the-shelf non-linear methods, which are impractical to fit directly on either the dense or the reduced genome-wide panel, feasible on the selected features with very low compute required.

We use the tabular foundation model without fine-tuning, and find that when given selected SNPs, performance improves on DL by 21.0% on average across all 2,922 proteins, with a higher test *R*^2^ for 2,197 proteins (75.2% of proteins). Improvements in predictive performance for these proteins may stem from a number of sources. First, underlying causal alleles that are copy number variants rather than single-nucleotide variants will be absent from the data, but tagged by combinations of nearby SNPs, which a non-linear model can exploit. Second, for sex- and age-specific proteins, predictive gains likely reflect non-additive effects of sex and age and the interaction of these with genotypes. Third, non-linear effects can simply reflect the phenotypic scale of measurement and not true underlying biology. Fourth, non-linear relationships between cis-acting variants and multiple variants in trans can reflect physical interactions or pathways. Fifth, hotspot regions of effects, such as ABO, FUT2 and ST3GAL4, which are shared across ≥ 100 of the 2,922 proteins, may reflect either glycosylation, or epitope binding. Finally, protein levels are measured on a single antibody-based platform and variants that alter antibody binding can change the measured value without changing abundance. Thus, we highlight that non-linear models can provide a way of improving out-of-sample prediction accuracy with reduced data, but predictive performance gaps between linear and non-linear models reflect a variety of underlying factors and should not be interpreted as direct evidence for non-linear genetic effects.

Our results suggest that, if a linear model of good performance is given one-hot encoded data of all segregating DNA variation, then performance will likely match that of non-linear models. Previous studies have also noted that missing causal variants in a sparse panel can be partially reconstructed from correlated SNPs by non-linear methods, producing gaps that vanish once the causal variants are included [3, 14, 15]. In fact, we show evidence of this for proteins with a substantial genetic component (Fig. 3): most of the previously reported advantage is attributable to how genotypes are represented at each locus and to marker density, so that the gain attributable to model non-linearity is considerably smaller than the original gap. While providing a linear model with all sequence variants is generally infeasible, we show that the joint linear gVAMP model trained on augmented one-hot encoded preselected genomic regions in Stage 2, obtains prediction accuracy that is competitive with machine learning. gVAMP also provides interpretable effect sizes that are compatible with the wide array of downstream GWAS tasks.

Our study has several limitations. First, our estimates come from 39,125 participants of self-reported “white British ancestry”, and while we show a case study of our selected regions replicating in Finnish and Icelandic cohorts, the portability of our findings to other populations remains untested [49]. Second, gVAMP treats covariates as additive and does not model interactions between covariates and SNPs, while we find that this does not strongly influence the selection of SNPs, it may cost some signal at the selection stage for proteins such as *ERBB3* and contribute to the small number of replication misses observed in deCODE. Third, Stage 1 is linear and additive, and ranks regions by their largest effect under a fixed variant percentage. Loci that act only through interactions, with little marginal additive effect, will not be selected. The non-linear signal we report is thus conditional on the linearly selected regions, a constraint shared with marginal association filtering. Finally, the tabular foundation model is used as a pretrained predictor, it provides no direct variant-level effect estimates, and it restricts the number of input features. Therefore, future work will focus on expanding this framework to a larger number of input features, to multi-task learning across the entire proteome and to the exploration of optimal ways of extracting feature-level weights.

Our framework can be applied to a wide range of open problems. For other molecular traits, such as gene expression, splicing, methylation, metabolite levels and single-cell expression, resources like OmicsPred that build linear genetic scores for thousands of traits at once [29] could add our tabular foundation model approach, improving these atlases efficiently without training a deep model for each trait. Our ablation sequence (encoding, then marker density, then non-linearity) could also serve as a standard benchmark before gains from machine learning are claimed for biological prediction tasks. For whole-genome sequence data, fitting a non-linear or deep model to the more than one billion variants observed in the UK Biobank [50] remains out of reach, whereas selecting regions from a thinned marker set and re-expanding them to full sequence density would be a realistic next step.

Searches for epistasis, for example with marginal or factorized epistasis models [51, 52], could likewise be restricted to the selected regions rather than all pairs of variants genome-wide, reducing both computational cost and the multiple-testing burden. The selected regions can also be passed to downstream fine-mapping methods such as FINEMAP and SuSiE [40, 41], or to deep learning approaches such as proteomics foundation models [53]. Used in this way, as a preprocessing layer that shrinks the input from millions of variants to thousands, Stage 1 makes such models cheaper to train and less prone to overfitting at biobank sample sizes.

The framework may also improve polygenic scores, as dense regions that capture causal variants rather than population-specific tags may transfer better across ancestries, and portability could be assessed region by region rather than score by score [49]. More generally, the same design applies whenever features greatly outnumber samples and are strongly correlated: a linear model selects the informative features, and a more flexible one then captures non-linear effects and interactions with covariates. Because message-passing methods already extend to non-linear likelihoods such as time-to-event data [43], joint selection on such outcomes followed by non-linear hazard models on the selected regions would bring the same approach to disease onset and progression.

In summary, this work shows that sparse variable selection brings high-dimensional genomic data within reach of cutting-edge off-the-shelf machine learning methods and we provide a framework on which the contribution of novel non-linear models to biological prediction can be assessed.

## Methods

### UK Biobank Pharma Proteomics Project data

For our analysis, we use protein abundance measurements from the UK Biobank Pharma Proteomics Project (PPP) dataset [23]. We include 2,923 unique proteins measured using the antibody-based Olink Explore 3072 proximity extension assay platform. Measurements are Olink NPX values, which are on a log2 scale. Each protein is standardized across individuals, ignoring missing values, to have zero mean and unit variance; missing values are then imputed as zero. All 39,125 participants are used for every protein.

### UK Biobank genetic data and covariates

We use genotype probabilities from version 3 of the imputed autosomal genotype data provided by the UK Biobank to hard-call single nucleotide polymorphism (SNP) genotypes for variants with an imputation quality score above 0.3. The hard-call threshold is 0.1, setting genotypes with probability ≤0.9 as missing. We retain SNPs with less than 5% missingness, a Hardy–Weinberg test *p*-value above 10^−6^ in unrelated European participants, and an rs identifier. We restrict the data to European-ancestry participants. We then further select SNPs with minor-allele frequency ≥0.002, giving a dense panel of 8,430,446 autosomal SNPs. From this panel, we retain one SNP from sets with LD *r*^2^ ≥ 0.5 within a 1 Mb window, giving the reduced panel of 887,060 SNPs. We also restrict the analysis to participants of self-reported white British ethnicity and Olink batches 0–6, following the previous DL analysis. To facilitate comparison with the previously published DL results, we only report 2,922 of the 2,923 proteins, as the published results for DL exclude the GLIPR1 protein.

We use covariates consisting of 151 columns encoding age, sex, assessment centre (21 columns), genotyping batch (106 columns), east-west and north-south location of their home, and genetic principal components 1–20, with one-hot encoding for categorical variables.

### Analysis approach

We use a two-stage pipeline to select protein-associated regions and predict protein abundance. In the first stage, we run gVAMP on the reduced additive SNP panel to identify protein-associated regions. In the second stage, we use the selected SNPs to fit gVAMP and XGBoost, and pass the highest-ranked of them to the tabular foundation model. Supplementary Fig. S1 shows the pipeline.

### Stage 1: Genome-wide gVAMP

Stage 1 fits genomic Vector Approximate Message Passing (gVAMP), a scalable Bayesian whole-genome regression method [30, 32], to the reduced panel of 887,060 genetic variants. Approximate message passing (AMP) [31, 54] refers to a family of iterative algorithms with several attractive properties, namely *(i)* allowing the use of Bayesian priors (see (4)), *(ii)* achieving Bayes-optimal performance in various settings [32–34, 55], and *(iii)* enabling association test statistics to be obtained via state evolution [56, 57]. Building upon the vector AMP algorithm of [32] and its efficient implementations [58, 59], genomic Vector Approximate Message Passing (gVAMP) is introduced in [30], which demonstrates its applicability to genome-wide association studies and whole genome sequence data. This framework is further extended to non-linear Weibull models and censored time-to-event data in [43].

In brief, gVAMP iteratively estimates the regressor with two main steps per iteration. The first (denoising) step computes a Bayes-optimal estimate of the current iterate given the prior, and then updates the prior using expectation-maximization [58]. The second (Linear Minimum Mean Squared Error, LMMSE) step approximates a ridge-like linear regression estimate. We solve the LMMSE equations by conjugate gradients and estimate the required traces using a random vector, as detailed below. To make this computationally tractable, the calculations avoid forming the rotated genetic matrix and inverting the matrix of the LMMSE system.

Here, we take a number of measures to improve the stability of the algorithm, we allow the inclusion of covariates, and we also change the internal parameter estimation to ensure stability under high sparsity, with the key difference with respect to [30] being the use of a local SVD. Due to the high data dimension, computing a global SVD is computationally infeasible and the local SVD is aimed at removing the highest source of correlation in the form of linkage disequilibrium (LD). This is crucial for the stability of the algorithm on the dense panel. The local SVD acts as a regularization because the Bayesian prior is placed on the rotated coordinates instead of the original SNPs, as described below. We now describe the full algorithm, whose steps are also summarized in Algorithm 1.

Let *N* be the number of training participants, *M* the number of physical SNPs, *P* the number of encoded genetic columns, and *C* = 151 the number of covariates. Let ***y*** ∈ ℝ^*N*^ contain the scaled protein measurements, ***X*** ∈ ℝ^*N*×*P*^ the standardized genetic data, and ***Z*** ∈ ℝ^*N*×*C*^ the covariates. We use

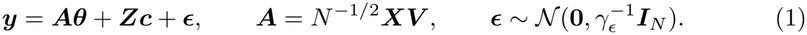

Here ***θ*** contains the genetic coefficients in the rotated coordinates, ***c*** the covariate coefficients, and ***V*** the block-diagonal rotation. The factor *N* ^−1*/*2^ is included in the gVAMP matrix products. To obtain coefficients for the unrotated, standardized genotypes, we use

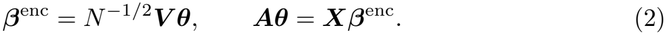

We divide consecutive genetic columns into blocks of at most 27 columns, without crossing chromosome boundaries. With three consecutive one-hot columns per SNP, a block contains at most nine SNPs. For a standardized block 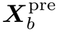 with *P*_*b*_ columns from *N*_pre_ participants, we calculate

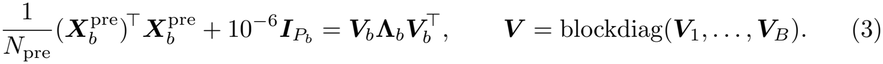

This transform rotates the data without whitening it. Columns are orthogonal within each preprocessing block for the participants used to compute the rotation, while correlations between blocks remain. Applying ***V*** to a vector costs 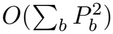. For Stage 1, we calculate the rotation once from the full reduced-panel genotype file before splitting participants. For Stage 2, described below, we calculate the rotation from the selected training genotypes for each protein.

#### Algorithm 1

gVAMP

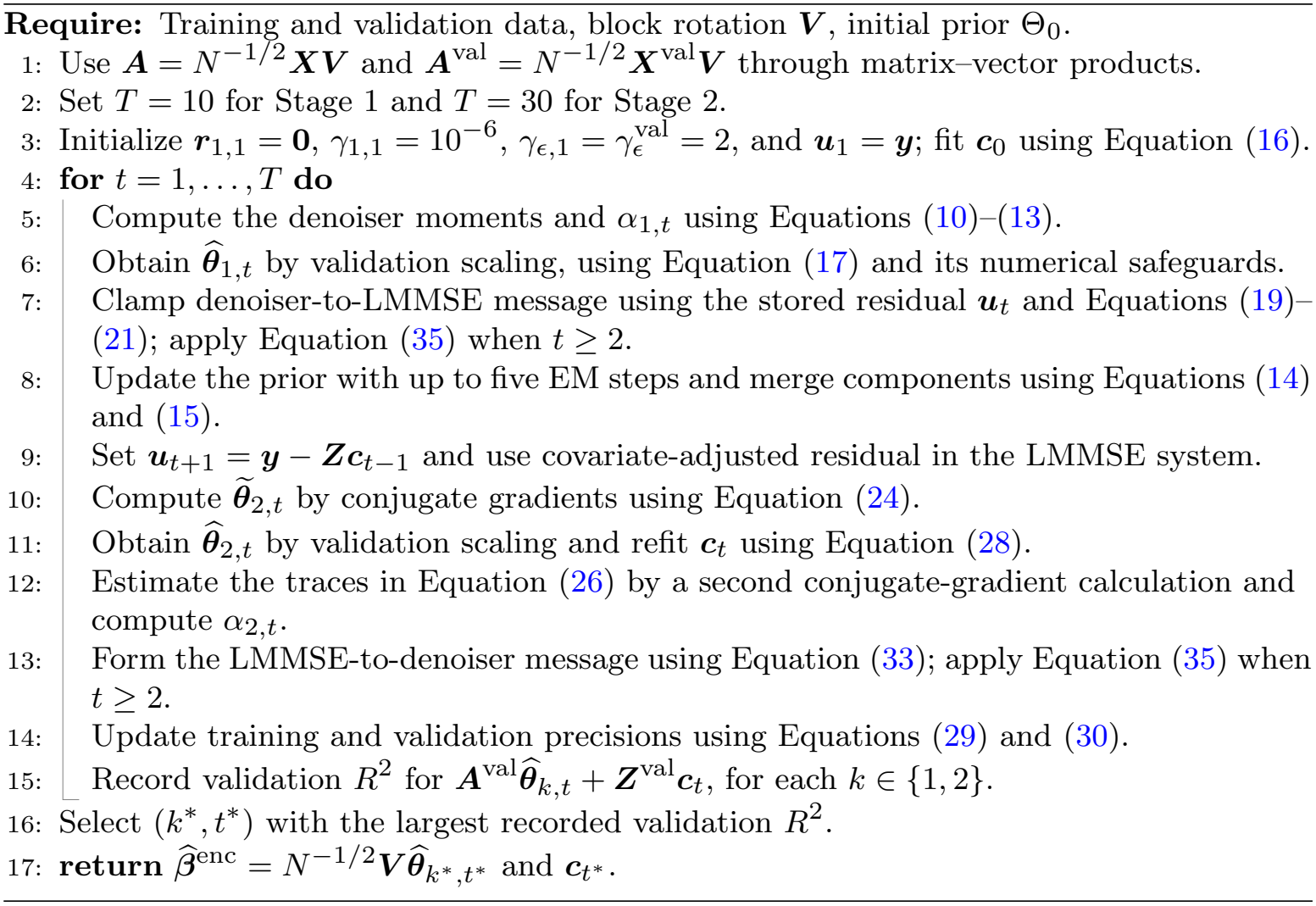

We employ a spike-and-slab Gaussian-mixture prior:

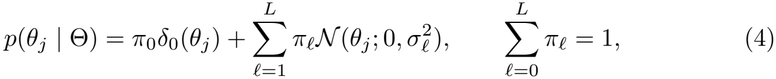

with parameters 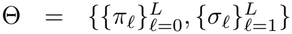 adaptively learned via expectation-maximization [60]. This models that most genomic coordinates have negligible effects while a small number have non-negligible effects on several scales, as in Bayesian mixture models for whole-genome regression [61]. We place this prior on the rotated coefficients *θ*_*j*_, with one mixture shared across genetic columns for each protein. The spike stays at zero, but its probability is updated along with the other mixture parameters.

In Stage 1, the initial spike probability is *π*_0_ = 0.9999 and the configured nonzero variance is *v*_1_ = 8.192 × 10^−5^. In Stage 2, the initial spike probability is *π*_0_ = 0.99 and the configured variances are

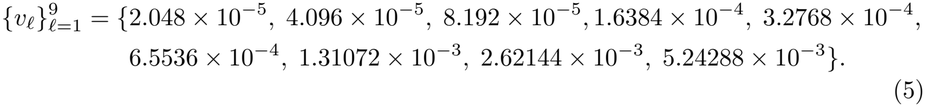

The corresponding initial variances in the internal coordinates are 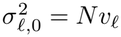. This scaling matches the *N* ^−1*/*2^ factor in Equation (1). The initial nonzero probabilities are inversely proportional to the configured variances and normalized to sum to 1 − *π*_0_.

At iteration *t*, the denoiser treats each incoming coefficient estimate as

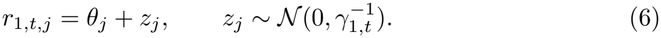

The parameter *γ*_1,*t*_ is the precision, or inverse variance, of this noise. For a nonzero prior component *l*, the conditional variance and mean are

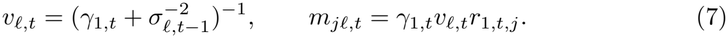

Let *w*_*jl,t*_ be the posterior probability that coefficient *j* belongs to mixture component *l*. For the spike and the nonzero components, respectively,

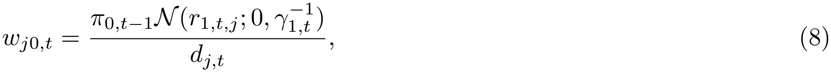

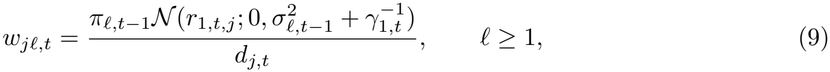

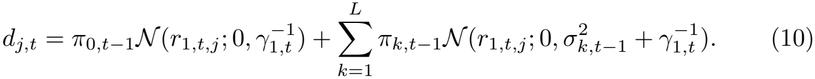

The posterior mean and variance are

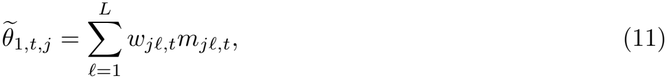

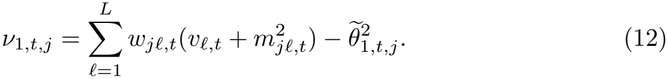

For the unmodified posterior mean, the derivative satisfies 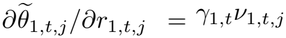. We clip each derivative to [10^−10^, 1] before averaging, then apply a lower bound of 10^−6^ to the average. Writing clip(*x*; *a, b*) = min{*b*, max{*a, x*}}, the value used in the update is

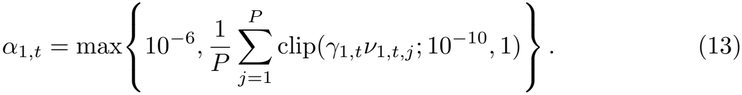

For numerical stability, the denoiser evaluates the component weights on a log scale and subtracts their maximum before exponentiation.

We update the prior by expectation-maximization (EM), holding ***r***_1,*t*_ and *γ*_1,*t*_ fixed. Using the posterior probabilities and moments above, one M-step gives

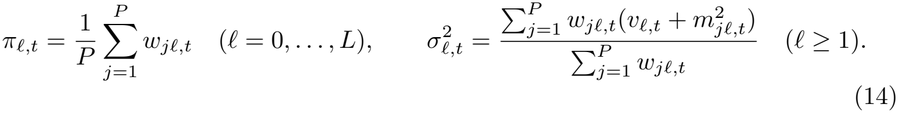

We repeat this for at most five EM steps per gVAMP iteration, stopping early if the relative changes in both probability and variance are below 10^−2^. After the EM loop, we merge components if

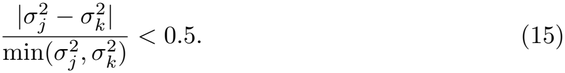

We add their probabilities and retain the variance of the lower-index component. For a comparison with the zero-variance spike, the denominator is replaced by 10^−7^.

We initialize ***r***_1,1_ = **0**_*P*_, *γ*_1,1_ = 10^−6^, and both training and validation noise precisions to 2. We first fit the covariates by least squares,

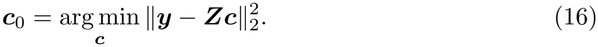

The two gVAMP steps exchange a coefficient vector ***r*** and its precision *γ*. A larger precision assigns more weight to that incoming estimate. We denote the unscaled output of step *k*∈ {1, 2} by 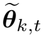 and its validation-scaled output by 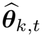; *k* = 1 is the denoising step and *k* = 2 the LMMSE step. For each step, we choose a scalar that minimizes validation squared error after subtracting the previous covariate prediction. With 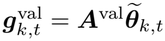 and 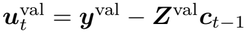,

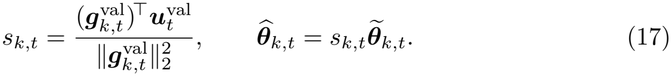

The parameter *s*_*k,t*_ is used to scale the genetic coefficients. As numerical safeguards, we set *s*_*k,t*_ = 1 if 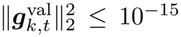 or if the ratio is not finite, and we clip *s*_*k,t*_ to [− 10^5^, 10^5^]. In the first iteration, ***r***_1,1_ = **0** gives 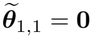, so that *s*_1,1_ = 1.

We use the denoising estimate to update the coefficient vector and precision passed to the LMMSE step. The derivative average *α*_1,*t*_ is given by Equation (13); it is not multiplied by the validation scale. Let 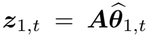 and let ***u***_*t*_ denote the stored training residual used in this update, ***u***_1_ = ***y***. The residual is updated before each LMMSE step, so ***u***_*t*_ = ***y*** − ***Zc***_*t*−2_ for *t* ≥ 2. Define

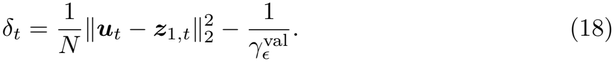

Here, 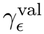 is the validation noise precision from the previous iteration (its initial value for *t* = 1). We use it, and not the training precision *γ*_*ϵ,t*_, because the validation residual is not reduced by overfitting to the training participants. Since this quantity might not be positive on ill-conditioned data, we use

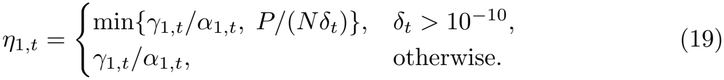

We proceed with

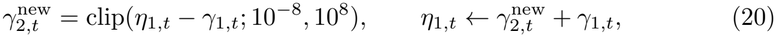

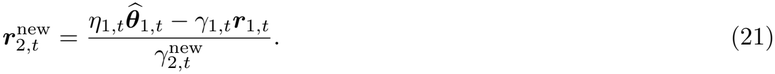

We then damp the vector and reciprocal precision as described below.

For the LMMSE step, define

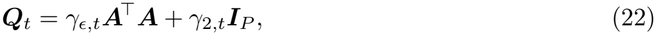

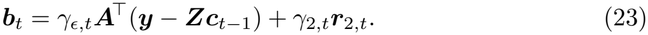

The unscaled LMMSE estimate solves

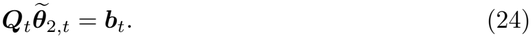

We solve this system by conjugate gradients without forming ***Q***_*t*_ or ***A***^⊤^***A***. Each solve uses at most 100 iterations and stops when the residual norm divided by the right-hand-side norm is below 10^−5^. The first solve starts from zero; later solves are warm-started using the previous unscaled conjugate-gradient solution.

We also need traces involving 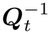, for which we use a Hutchinson estimator [62]. We approximate them using a vector ***z***∈ {− 1, +1}^*P*^ with random signs and a second conjugate-gradient calculation,

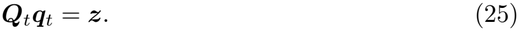

This calculation has the same matrix as the LMMSE system but a different right-hand side. It gives

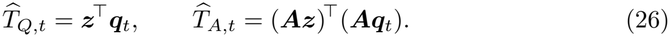

The first expression estimates 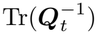 and the second estimates 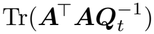, crucially without computing an inverse. The trace calculation is initialized with zero and uses the same iteration limit and residual tolerance as the LMMSE calculation. It stops early if the relative change of the estimated divergence is below 10^−8^. We use

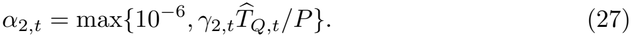

Given the validation-scaled LMMSE estimate 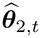, we refit the covariates:

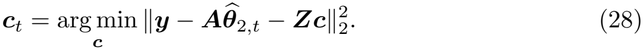

We use normal equations with pivoted elimination. Whenever a pivot has magnitude below 10^−12^, 10^−6^ is added to it.

The training-noise precision is updated by

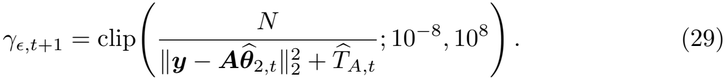

This update uses the full protein measurement and does not subtract the covariate estimate. For most proteins, subtracting the covariate estimate made little difference in *R*^2^, but not subtracting it resulted in overall better stability. The validation-noise update, in contrast, includes covariates:

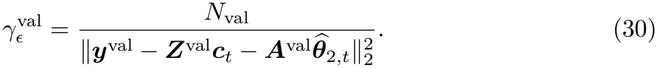

We update the validation precision only when its squared-residual denominator exceeds 10^−15^; otherwise we retain the previous value.

The LMMSE estimate is passed back to the denoising step:

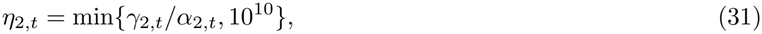

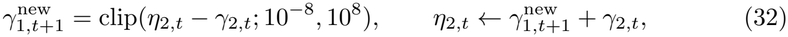

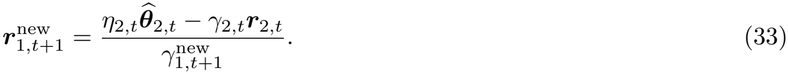

Starting from the second iteration, we damp both the iterate and the precision:

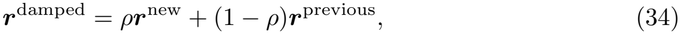

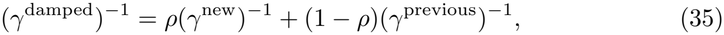

with *ρ* = 0.2. We then select the best regressor based on validation-set *R*^2^:

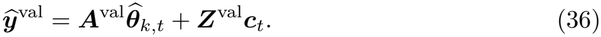

We finally predict on the test set in the same way as for validation.

We implement gVAMP in C++, distributing genetic columns across MPI workers and using OpenMP within each worker. We read the genotypes from packed PLINK BED files and apply the local rotations during matrix-vector products, without constructing the full rotated genetic matrix. We always apply the genetic matrix to vectors, so no products between large matrices are computed. We also use the bit-level encoding of the genetic data from the original gVAMP implementation, which substantially reduces runtime and memory (as there are only 4 possible values for each SNP, including NaN). The small block rotations on the selected dense panel subset are computed during each run.

We use additive genotypes and run at most 10 iterations. We standardize each nonconstant SNP column to zero mean and unit sample variance separately in the training, validation and test sets, using the genotypes of each set only. For each set, we calculate the SNP mean from observed genotypes among participants with non-missing protein values (here all participants of the set, as missing protein values are imputed). Standardization is equivalent to imputing missing genotypes with this mean and then centering and scaling the completed column. Missing standardized genotypes are therefore set to 0. Constant columns are retained as zero columns. The local SVD acts on the genetic data only; the 151 covariates are fitted separately. To select regions, we use the regressor of the LMMSE step (*k* = 2) from the iteration with the highest validation score of this step. We rotate its coefficients back to the original genetic coordinates before scoring regions.

### Stage 1: Region selection

To select the intervals to be considered in Stage 2, we divide the genome according to GENCODE protein-coding gene windows and intergenic regions which lie between coding regions [63]. We greedily select regions ordered by the largest absolute regression coefficient among its variants until we reach a threshold on the number of SNPs selected.

The selection variant percentages are 0.1% and 0.01% of the reduced-panel SNPs, corresponding to retained fractions *q*∈ {10^−3^, 10^−4^}. For 887,060 SNPs, this corresponds to around 887 and 89 SNPs. We always add complete regions, so the number of selected SNPs can exceed the variant percentage. The process favors including potential signal over excluding noise.

We construct gene regions from GENCODE v48lift37 protein-coding gene intervals, with 1 kb added on each side. Overlapping gene regions remain separate candidates. Intergenic intervals are all intervals in the complement of the union of the coding regions. We split large intergenic intervals into smaller intervals of equal size, using the larger SNP count of the two adjacent merged gene intervals as the maximum size. We do not extend intervals across chromosomes.

Let *C*_*g*_ denote the set of reduced-panel SNPs in region *g*. We score each region by

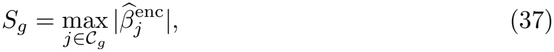

where 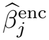 is the back-transformed coefficient. We add regions in decreasing score order until the union of their SNPs reaches the variant percentage. Overlapping regions do not count the same SNP twice toward the variant percentage.

### Stage 2: Dense remapping and one-hot encoding

We next map the selected regions to the dense panel. To do so, we first merge adjacent intervals that were selected, separately on each chromosome. A merged interval containing *m* SNPs is extended by ⌈0.01*m*⌉ reduced-panel positions on each side, stopping at chromosome boundaries. For each merged interval, we retain dense-panel SNPs between the resulting first and last base-pair positions, including the endpoints, and merge overlapping ranges.

The selected SNPs are then one-hot encoded as in (39). For participant *i* and protein measurement *y*_*i*_, let *g*_*ij*_ ∈ {0, 1, 2} denote the genotype at SNP *j*, and let ***z***_*i*_ denote the covariates. We write

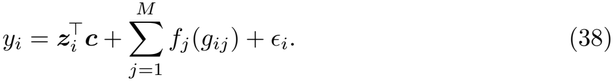

Here *M* is the number of SNPs, and *f*_*j*_(*g*) = *β*_*j*_*g* for an additive model. For one-hot encoding,

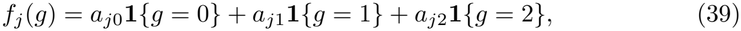

allowing separate effect sizes. The genetic columns become

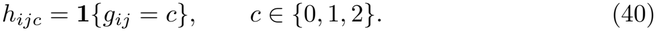

One-hot encoding thus increases the number of features and introduces linear dependence between the three centered columns at each SNP.

### Stage 2: gVAMP on the selected genomic regions

Stage 2 passes the regions selected from Stage 1 to a series of different models. We pass four types of data: the densely remapped selected regions with selection variant percentages of 0.1% or 0.01%, with and without one-hot encoding. We thus run gVAMP again four times on these data sets together with the 151 covariates. With one-hot encoding, the gVAMP predictor remains linear in these features and can capture within-locus dominance effects. It contains no products between different SNPs and therefore no explicit between-locus interactions.

### Stage 2: Non-linear modeling using XGBoost

To capture non-linear relationships and interactions among SNPs associated with protein concentrations, we apply the XGBoost framework to the four sets of regions identified in Stage 1, as illustrated in Supplementary Fig. S1. We additionally include 151 covariates by concatenating them with the SNP genotype matrix of the selected regions, and standardize the resulting design matrix column-wise. We use the Python `xgboost` library, with hyperparameter optimization performed using `GridSearchCV` from the `scikit-learn` library. The XGBoost model is trained with 100 estimators, an early-stopping criterion of 10 rounds, a subsampling rate of 0.8, a learning rate of 0.1, and the squared-error objective function. Hyperparameters optimized during the grid search include the maximum tree depth (max_depth ∈ {2, 3}), minimum child weight (min_child_weight ∈ {10, 100}), *l*_2_ regularization parameter (*λ* ∈ {1, 10}), *l*_1_ regularization parameter (*α* ∈ {0, 1}), and the minimum loss reduction parameter (*γ* ∈ {0, 0.1}). The optimal model is selected based on the validation-set *R*^2^ score, using the validation participants for the hyperparameter grid search and early stopping. The selected model is then refitted on the training and validation participants.

### Stage 2: Tabular foundation model

As a second non-linear learner, we use NVIDIA Kumo Tabular [36] (Kumo-Tabular 1.0, large), a pretrained tabular foundation model that predicts by in-context learning. We do not train or fine-tune the model: for each protein, the 35,125 training and 2,000 validation participants are given with their protein values as context, and the model predicts the test participants.

Each ensemble member of the model reads at most 500 columns, so we pass only the 1,024 variants ranked highest by gVAMP (all variants with a non-zero coefficient if there are fewer). For each protein and split, we always take the Stage 2 gVAMP fit at the 0.1% variant percentage, at the best iteration selected on validation data, and rank the variants by the Euclidean norm of the three regressor entries corresponding to a one-hot encoded variant (by the absolute coefficient when the gVAMP fit itself uses additive encoding, as in the first column of Table 1a). For one protein (KLRD1), the gVAMP run on the 0.1% selection did not converge and we use the fit at 0.01%.

For inference, we pass these variants with additive encoding, together with the 151 covariates, which enter as 26 columns: the 24 numerical covariates, and assessment centre and genotyping batch as one categorical column each in place of their 127 one-hot columns. With 1,024 variants we use 20 ensemble members, so that each variant outside the 128 highest-ranked ones is read approximately 8 times. Compared to the default implementation, we fix some columns for each ensemble member: age, sex, the two categorical covariates (assessment centre and genotyping batch, each merged into one column) and the 128 highest-ranked variants. We make two small custom modifications to the Kumo model. The remaining columns are chosen at (pseudo) random, such that each variant is read by approximately the same number of ensemble members. The prediction is the mean of the predicted quantiles, and all other settings are the defaults of the model. Both changes are added as processing steps through the interface of the library, we do not change the source code of the model.

### Comparison against marginal selection

To compare our selection based on gVAMP with the selection by marginal association, we run Kumo and XGBoost on 1,024 SNPs with additive encoding together with the covariates. Here, XGBoost takes the same input as Kumo to make the comparison more clear.

Marginal selection takes the 1,024 SNPs with the smallest *p*-values of a marginal association test on the dense panel training set, residualized for the covariates (PLINK 2 v2.00a6LM, `--glm` with `qt-residualize`). Since this can end up selecting a whole locus of highly LD correlated SNPs, we also compare a clumped version, which takes the lead variants of the 1,024 clumps with the smallest *p*-values, so that only a single lead variant is selected among nearby variants with *r*^2^ ≥ 0.2 within 1 Mb.

### Comparisons of prediction performance

The analysis contains 39,125 participants with Olink protein measurements, imputed genotypes, and covariates. We split the data into 35,125 training, 2,000 validation, and 2,000 test participants, using the same split for all proteins. We use validation data to select optimal gVAMP and XGBoost iterates and hyperparameters. The final models are evaluated on the test set. We use the same participant split for gVAMP and XGBoost and for the different SNP panels in each run. We randomly permute participant indices with `numpy.random.default_rng(seed)`, assign the first 2,000 participants to the test set and the next 2,000 to validation, and use the remaining participants for training. Within each subset, genotype rows retain their original order.

For the test set *R*^2^ we use

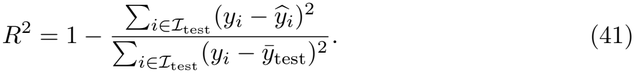

Here 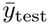 is the mean protein measurement in the test set. XGBoost calculates this value with `sklearn.metrics.r2_score`, also used in the stated evaluation of the previous DL method [38]. The tabular foundation model and the refitted DL approach are scored with the same definition. The gVAMP implementation uses a slightly different scaling for validation and test logs, 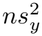, where 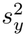 is the sample variance calculated with divisor *n* − 1. We have

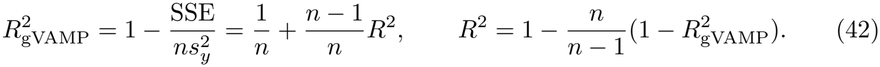

All gVAMP values reported in this paper are converted to *R*^2^ according to Equation (42) to match the other methods.

### Proteome-wide analysis

We first analyze the 2,922 protein panel using the first of our splits for all proteins, so no interval over splits is available. For the tabular foundation model we report a bootstrap interval, given by the 2.5th and 97.5th percentiles of its test *R*^2^ over 1,000 resamples of the test participants. For gVAMP and XGBoost we report the point estimate only. We count a protein as above (below) the published DL estimate when the interval of the tabular foundation model lies entirely above (below) the published DL interval, and as above XGBoost or gVAMP when it lies above their point estimate. We apply these interval rules only among the proteins with a test *R*^2^ of the tabular foundation model of at least 0.2. All other counts of proteins, such as the numbers with a higher test *R*^2^ than the published DL estimate or with a difference larger than 0.1, compare point estimates.

For the differences to the published DL values (Fig. 3b,c; Supplementary Figs S5 and S7), we combine the reported intervals under an assumption of independent errors. For each protein, let *r*_*m*_ and *r*_DL_ denote the reported *R*^2^ estimates, with respective 95% intervals [*l*_*m*_, *u*_*m*_] and [*l*_DL_, *u*_DL_]. Under an independence approximation, we construct an approximate 95% interval for Δ_*m*_ = *r*_*m*_ − *r*_DL_ with bounds:

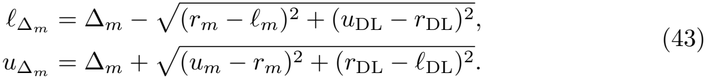

If 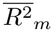 and 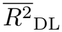 denote the method and DL means, the relative improvement is

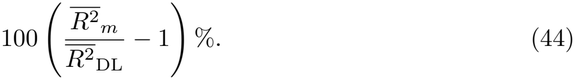

### Structured comparisons at 34 proteins

For the 34 protein comparison, we compare three choices in the second stage: additive encoding of selected SNPs from the reduced panel, one-hot encoding of selected SNPs from the reduced panel, and one-hot encoding of SNPs mapped to the dense panel. In all three, gVAMP and XGBoost use the selected SNPs, rather than the whole genome-wide panel, and the tabular foundation model its 1,024 variants with additive encoding. gVAMP, XGBoost, the tabular foundation model and the refitted DL approach (described below) are run on five random train–validation–test splits. For each of them we report the mean over the five splits with a 95% *t*-interval, 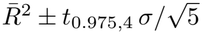, where *t*_0.975,4_ = 2.776 is the 97.5th percentile of the *t* distribution with four degrees of freedom, which gives a two-sided 95% interval, and *σ* is the sample standard deviation of the five split-level scores. To compare two of these models, we compute their difference for each split and form the same *t*-interval over the five split-wise differences (Table 1b). The published DL estimates come from a single split for which we report the bootstrap intervals of the previous work, given by the 2.5% and 97.5% percentiles.

For the 34 proteins, we also refit the DL approach of [38] using the published software EIR-auto-GP (https://github.com/arnor-sigurdsson/EIR-auto-GP, commit `fb41457`), on our five splits and with our covariates (150 of the 151 columns; one linearly dependent column is removed). EIR-auto-GP tests each variant for association with the protein on the training and validation participants, retains the variants below a *p*-value threshold, and averages the predictions of ten networks. On the dense panel, we use thresholds of 10^−4^ and 10^−5^ and report, for each protein and split, the threshold with the higher validation *R*^2^. On the reduced panel, we use 10^−3^ and 10^−4^ on the first split only. To limit the data read in each run, we first restrict the genotypes to the variants with *p <* 10^−3^ (dense panel) or *p <* 10^−2^ (reduced panel) in an association test on the training participants. Each run uses 24 CPUs. With its own selection, the approach does not finish within the time limit for *MICB* /*MICA* (10 hours on the first split), and for 19 of the 165 remaining fits only one of the two thresholds is available, which is then the one reported.

For the comparison on gVAMP-selected variants, we skip the variant selection of the software and train three networks on the 1,024 dense-panel variants passed to the tabular foundation model. On the first split, three and ten networks both give mean validation *R*^2^ of 0.739 (as well as a mean test *R*^2^ of 0.7396 and 0.7402, respectively) over the 33 proteins for which the ten-network run finishes, so three is chosen to optimize runtime without significant loss of prediction power.

### Runtime analysis

We report CPU-hours as the number of reserved CPUs multiplied by the elapsed time, per protein and split. For gVAMP, Stage 1 takes 12.8 CPU-hours (19 minutes for 40 CPUs); region selection, dense remapping and the local SVD take 0.3 CPU-hours with 2 to 8 reserved CPUs, and the Stage 2 fits for both variant percentages 2.1 CPU-hours (medians). The Stage 2 value refers to all proteins in the first split, and the value is 2.7 CPU-hours for the 34 proteins. This gives about 15 CPU-hours per protein. This can also be further improved at the cost of a slight loss in performance: for 2 iterations in Stage 1 and 10 in Stage 2, the 34 proteins reach 99.7% of the mean test *R*^2^ of the pipeline with 10 and 30 iterations in the first split, at about a third of the compute (Supplementary Fig. S10). XGBoost takes about 0.6 CPU-hours for both variant percentages. The DL approach takes on average about 305 CPU-hours with its own selection, summed over the two thresholds and with runs that reached the time limit (10 hours on 24 CPUs) counted at that limit.

The DL approach takes on average 26.6 CPU-hours with three networks on the 1,024 gVAMP-ranked variants which, summed to the 15 CPU-hours of the gVAMP pipeline that provides these variants, gives the 42 CPU-hours reported in the Results. The tabular foundation model takes about 1.5 minutes per protein on one NVIDIA H100 GPU.

### Distribution of selected cis and trans regions

To better understand the roles of cis and trans regions separately, we further use the GENCODE v50lift37 annotations to split the selected regions, defining cis as spanning 1 Mb upstream and downstream of the transcription start site (TSS), and classifying the remaining selected regions as trans. We primarily search for the canonical transcript, with the basic transcript, other transcript annotations, gene-level information, or manual annotation as fallbacks when necessary. The TSS accounts for DNA strand orientation, using the end position for genes on the negative strand. For the 34 protein panel, we model the plasma abundances separately using only cis or only trans genetic regions, including covariates. We then compare the individual cis and trans models with the full model, which uses all selected regions (Supplementary Fig. S12). Note that the cis and trans models are fitted independently, with no constraint that their individual performances should sum to the performance of the full model.

We further plot the total counts and positions of selected cis and trans regions (Supplementary Figs S14 and S17), and plot the distribution of trans-region counts across the full 2,923 protein panel including GLIPR1 (Supplementary Fig. S13). Finally, we also plot the trade-offs between prediction *R*^2^ and the number and total base-pair coverage of selected regions, and summarize the association between the region count and *R*^2^ using Pearson correlation (Supplementary Fig. S15). We note that these are counts of selected regions for the 0.1% threshold for all proteins.

### Replication in FinnGen and Icelandic data

We validate our findings by replicating in an independent FinnGen cohort using both Olink and SomaScan technologies [64], as well as the Icelandic deCODE cohort [22]. The analysis is restricted to variants and proteins present in both datasets. For FinnGen, we lift GRCh37 positions to GRCh38 with `pyliftover`. For the deCODE data, we match SNPs by rsID, retaining the first summary-statistic record when an rsID is repeated.

For each protein, we mark dense-panel SNPs as selected when their original positions fall within the intervals in its selection table. The replication uses the 0.1% selection variant percentage. For each external dataset, we calculate enrichment using only matched SNPs with available external *p*-values. The available proteins vary across resources; unavailable proteins are not counted as replication misses. We compare the odds of an external association inside and outside the selected regions:

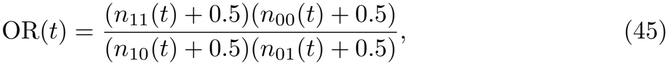

where *n*_*ab*_(*t*) denotes the resulting cell counts, *a* = 1 indicates that a variant lies inside a selected interval and *b* = 1 indicates that it passes the threshold. The 0.5 continuity correction keeps the score finite when a cell is empty and has little effect when cell counts are large. For significance, we use several thresholds *t* ∈ {5 × 10^−8^, 5 × 10^−7^, 5 ×10^−6^, 5 × 10^−5^, 5 × 10^−4^, 5 × 10^−3^, 0.05, 0.5}.

For each threshold, we classify SNPs by whether they lie inside a selected interval and whether their external *p*-value is below *t*. We add 0.5 to all four cells at every threshold. We count a hit when at least one matched external SNP with *p < t* lies in a selected interval, and a miss otherwise. For a miss, *n*_11_(*t*) = 0 and the odds ratio is produced by the continuity correction above.

### Pathway, network, expression and regulatory database evidence

From the 2,922 proteins, we consider those with a gVAMP test *R*^2^ ≥ 0.05 and select the 100 proteins with the lowest part of the selected signal that lies within 1 Mb of the protein’s own gene. We measure the selected signal of a protein by its summed squared region scores 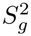, where *S*_*g*_ is the largest absolute Stage 1 gVAMP coefficient in region *g* (Equation (37)). In this analysis, distances are measured from the protein-coding gene, and not from the TSS as in the cis and trans analysis above, and trans is defined as more than 1 Mb from the gene in either direction. For each of the 100 proteins, we take the two strongest trans loci, which gives 198 protein–locus pairs (98 proteins have two trans loci; KIR2DL2 and LEG1 have only one.

Of these, we retain the 161 pairs in which the locus carries at least 5% of the selected signal of the protein; the 37 excluded pairs each carry less than 4.4%. Every protein retains at least one locus (61 proteins two, 39 proteins one). These 161 protein– locus pairs are the trans loci reported in the Results and in Supplementary Fig. S16. Because the same genomic region can be selected for several proteins, the 161 pairs fall in 76 distinct genomic regions (merging loci across proteins that overlap or lie within 250 kb of each other). Around each locus, we identify the protein-coding genes overlapping its span ± 50 kb (median 13 genes) using the UCSC Genome Browser, hg19 RefSeq Select track.

A locus is supported by a database if at least one of its protein-coding genes passes the evidence rule of that database against the protein. For pathways, we use the Reactome gene sets, release 98, and require a shared pathway. The Reactome shares in the Results and in Supplementary Fig. S16b count only pathways of at most 100 genes, whereas the Reactome row of Supplementary Fig. S16a, and therefore its two combined rows, also counts larger pathways. For networks, we use STRING 12.0 (*Homo sapiens*) without the text-mining channel and require a combined score of at least 0.4 (STRING’s medium-confidence threshold). We recompute the combined score from the remaining six channels (neighborhood, gene fusion, phylogenetic co-occurrence, co-expression, experiments and curated databases) with STRING’s scoring scheme: the prior (0.041) is removed from each channel score, the resulting scores *s*_*i*_ are combined as 1− ∏_*i*_(1 − *s*_*i*_), and the prior is added back once. Recomputing with text mining included reproduces STRING’s published combined scores to within 0.002. For physical protein–protein interactions, we use IntAct, human, with MI ≥ 0.45 and negative results excluded. For protein complexes, we require membership in the same curated complex of the Complex Portal. For transcription factor (TF) binding, we test whether a TF encoded in the locus binds within 1 kb of the protein’s TSS, using the UniBind Robust collection (hg38) and the ENCODE TF ChIP clusters with a score of at least 600 (UCSC encRegTfbsClustered, hg38). For paralogues, we use Ensembl paralogues with at least 40% identity. For cell types, we use the single-cell type specificity of the Human Protein Atlas, version 25.1, and require that both genes are “cell type enriched” or “group enriched” in the same cell type. In Supplementary Fig. S16a, “Any of the below” counts the loci supported by at least one of these rules, and “Any molecular link” does the same without paralogues and cell types.

For Supplementary Fig. S16b, we split the 161 loci by how many of the 2,922 proteins share the top region of the locus: fewer than 10 (35 loci), 10–99 (64 loci) and at least 100 (hotspots, 62 loci). For glycosylation, we use the UniProt glycosylation features and compare the proportion of proteins with a glycosylation site between the proteins tied to the ABO, FUT2 and ST3GAL4 regions (36 of 39) and those that are not (43 of 61), using a two-sided Fisher’s exact test.

We also examine enhancer–gene links with GeneHancer double-elite interactions (UCSC, hg19), expression across tissues with the GTEx v8 median TPM across 54 tissues (best Spearman correlation on log_2_(TPM+1) between the protein and a gene in the locus, instead of a binary indicator), and mechanism classes with GO term names from BioMart. As a sensitivity analysis, we repeat the STRING test with text mining included, calling a link when STRING’s published combined score is at least 0.4. These analyses do not enter the shares reported in the Results or in Supplementary Fig. S16.

For each database, we build a binary indicator table of the 100 proteins against the 161 trans loci. Each cell records whether any protein-coding gene in that locus (span ± 50 kb) passes the evidence rule against that protein. To build a randomized baseline, we randomly re-pair proteins with loci. In each of 10,000 draws, we randomly permute the 100 protein labels and assign each protein’s set of loci (one or two) to the protein its label is permuted to. For example, if protein A is mapped to protein C, both of A’s loci are scored against protein C. Thus, in each draw every protein receives the set of loci of exactly one protein and every locus is scored exactly once, while the loci (their genes) and the proteins (their annotations) are unchanged. As only the protein–locus pairing is randomized, the test asks whether a locus links to its own protein more often than to another of these 100. For each draw, we calculate the proportion of loci that are supported by the protein they are assigned to. For each test, we compute the baseline mean and its 2.5th–97.5th percentiles, the fold (observed share divided by baseline mean), and a one-sided *p* = (1 + draws at or above the observed share) / 10,001. The smallest possible *p* is 0.0001.

This baseline comparison has the following limitations. The null only covers these 100 proteins, which are selected for a low cis share of the variance explained. Permutations are not constrained, so a protein can occasionally be mapped to itself (on average about one per draw). In 5.4% of shuffled pairs, the protein receiving a locus has its own real locus at the same top region, so some real signal ends up in the baseline; at the ABO, FUT2 and ST3GAL4 hotspots this rises to 14.8%. For both of these reasons the baseline is conservative, especially at the hotspots. However, the baseline controls for locus size, as a gene-rich locus such as the ABO region is just as easy to “support” in the shuffled draws as in the real data, and for annotation depth, as each protein appears exactly once per draw, so that well-annotated proteins (many STRING partners or pathways) do not strongly influence the result. We exclude STRING text mining from the reported shares because existing papers on protein–genotype associations mention these pairs in their text.

## Acknowledgments

We thank members of the Medical Genomics group at ISTA for their comments, which improved this manuscript. We would like to acknowledge the participants and investigators of the UK Biobank study. High-performance computing was supported by the Scientific Service Units (SSU) of IST Austria through resources provided by Scientific Computing (SciComp). KK and MM were funded in part by the Austrian Science Fund (FWF) 10.55776/COE12. For the purpose of open access, the authors have applied a CC BY public copyright license to any Author Accepted Manuscript version arising from this submission. KK and MM were partially funded by the European Union (ERC, INF2, project number 101161364). Views and opinions expressed are however those of the author(s) only and do not necessarily reflect those of the European Union or the European Research Council Executive Agency. Neither the European Union nor the granting authority can be held responsible for them. MRR and JB were funded by an SNSF Eccellenza Grant to MRR (PCEGP3-181181).

## Author Contributions Statement

KK, MM and MRR conceived the study. KK, JB, MM and MRR designed the study. KK derived the model and the algorithm, with contributions from JB, SO, MM, MRR. KK and JB prepared the data. KK and JB wrote the software, and conducted the analyses. KK, JB, SO, MM and MRR wrote the paper. All authors approved the final manuscript prior to submission.

## Author Competing Interests

All other authors declare no competing interests.

## Data Availability

This project uses the UK Biobank data under project number 35520. This work uses data provided by patients and collected by the NHS as part of their care and support. UK Biobank genotypic, phenotypic and linked healthcare data is available through a formal request at (http://www.ukbiobank.ac.uk). All summary statistic estimates are released publicly on Dryad: https://doi.org/XXXXX. Source Data are provided with this paper.

## Code availability

The gVAMP implementation and the scripts of the pipeline are available at https://github.com/tratormo/gVAMP-selection-protein (version 1.0.0).

## Supplementary information

### Supplementary figures

**Fig. S1.**
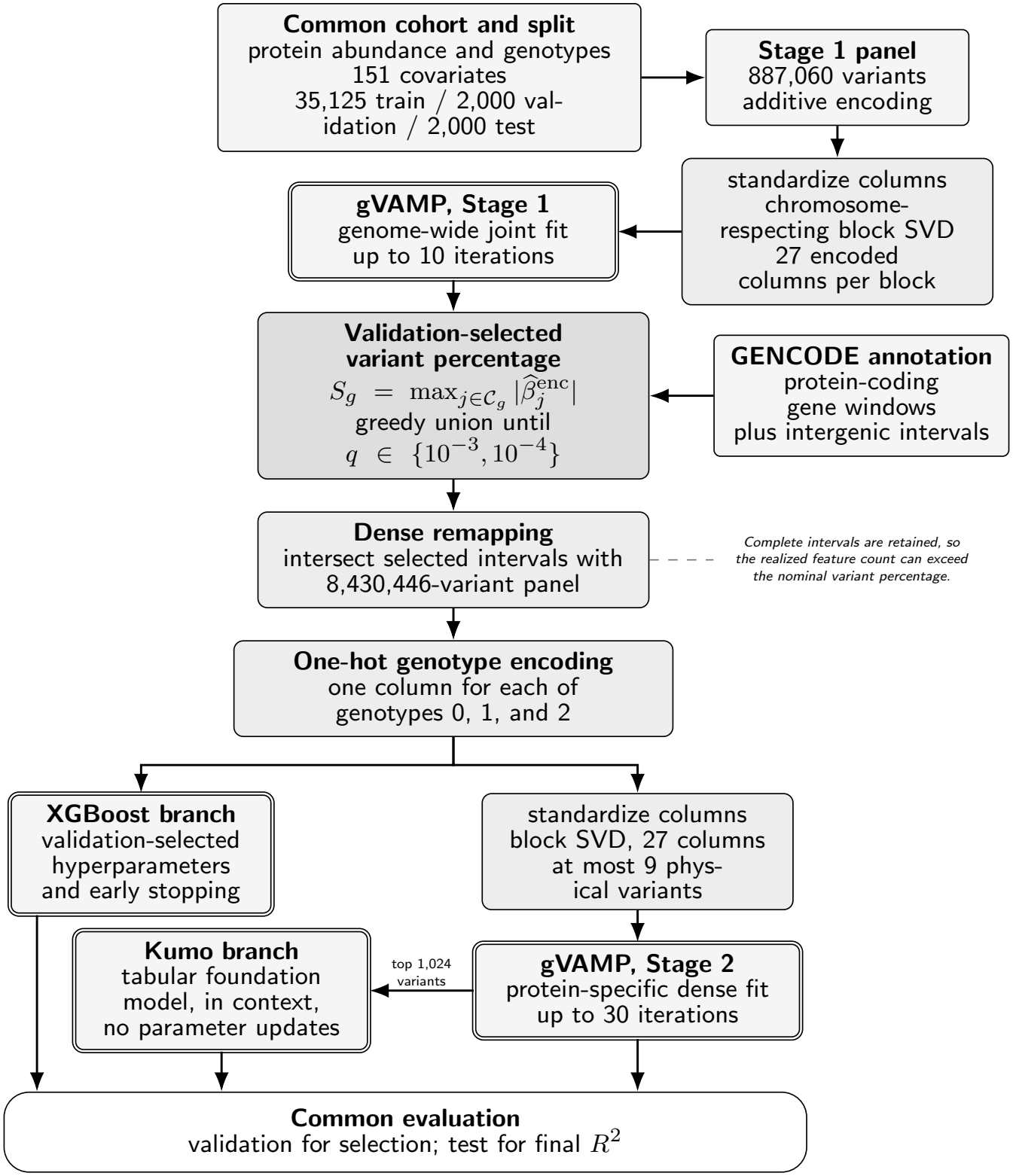
Detailed two-stage prediction workflow. Stage 1 fits an additive joint model to the 887,060-variant panel and ranks GENCODE-derived gene and intergenic intervals using the largest absolute back-transformed coefficient. Selected intervals are mapped to the 8,430,446-variant panel and expanded to three genotype-class columns per physical variant. The resulting protein-specific subset is the common downstream genetic input. gVAMP applies a new local block rotation before the Stage 2 fit, whereas XGBoost is trained directly on the selected columns and covariates. For the tabular foundation model, the 1,024 selected variants ranked highest by the Stage 2 gVAMP fit are passed with additive encoding, together with the covariates, to the pretrained model, which predicts the test participants in context from the training and validation participants without any parameter update. Validation data determines best iterate and hyperparameters.

**Fig. S2.**
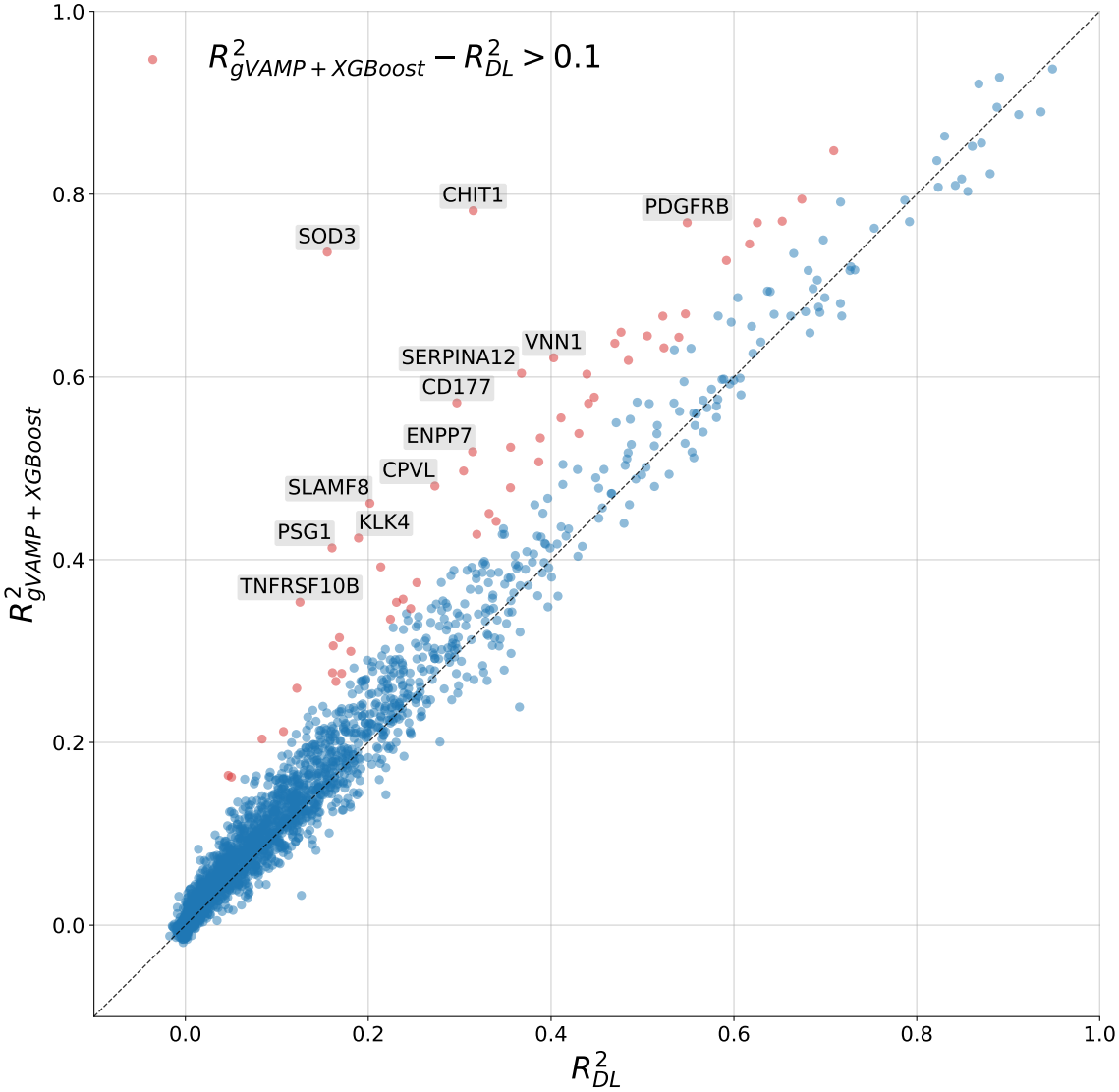
Out-of-sample prediction of XGBoost across the plasma proteome. Test *R*^2^ of XGBoost run on the features obtained via our two-stage pipeline against the DL approach in [38] for 2,922 proteins, in the format of Fig. 2a. Mean test *R*^2^ is 0.1081 for XGBoost and 0.0951 for DL, a 13.6% relative increase, and XGBoost achieves a higher test *R*^2^ for 1,945 proteins (66.6%). The difference exceeds 0.1 in favor of XGBoost for 56 proteins (red) and in favor of DL for one (*TACSTD2*). Protein-coding gene names are labeled when the difference exceeds 0.2.

**Fig. S3.**
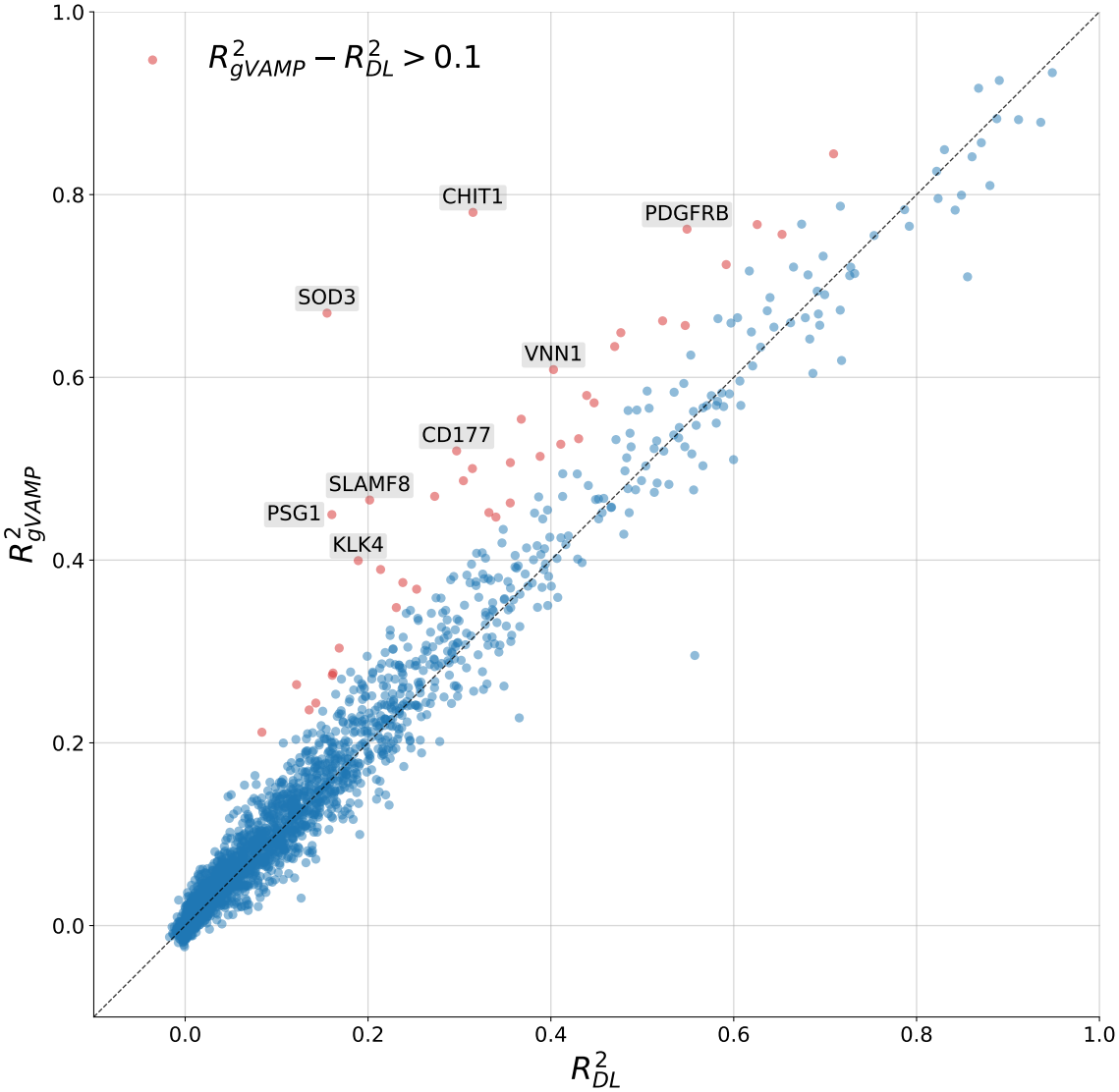
Out-of-sample prediction of the linear gVAMP predictor across the plasma proteome. Test *R*^2^ of the Stage 2 gVAMP predictor (dense panel, one-hot encoding) against the DL approach in [38] for 2,922 proteins, in the format of Fig. 2a. Mean test *R*^2^ is 0.1017 for gVAMP and 0.0951 for DL, a 6.9% relative increase, and gVAMP achieves a higher test *R*^2^ for 1,625 proteins (55.6%). The difference exceeds 0.1 in favor of gVAMP for 40 proteins (red) and in favor of DL for three (*MST1, PAEP* and *TACSTD2*). Protein-coding gene names are labeled when the difference exceeds 0.2.

**Fig. S4.**
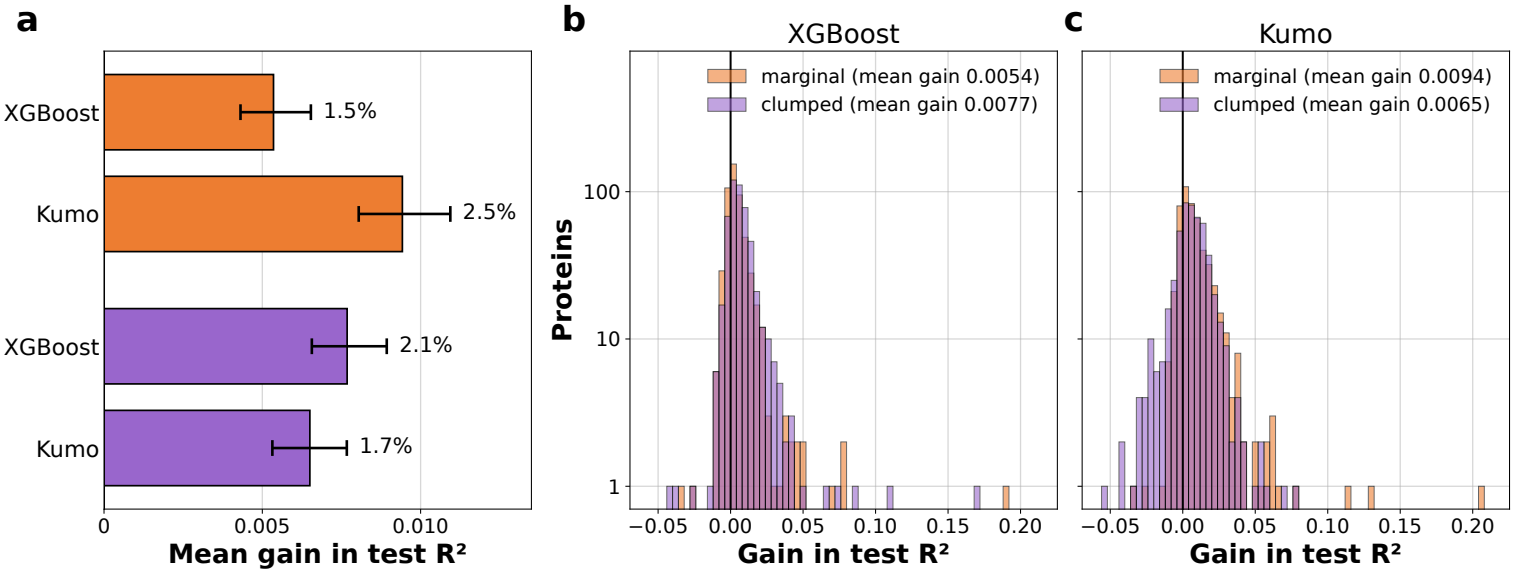
Selection by gVAMP against selection by marginal association. All panels use the 516 proteins with a Kumo test *R*^2^ of at least 0.2 on the first split. Kumo and XGBoost are run on 1,024 variants with additive encoding and covariates. We compare the following selections of 1,024 variants: (i) those ranked highest by gVAMP, (ii) those with the smallest marginal association *p*-values (marginal, orange), or (iii) the lead variants of the 1,024 clumps with the smallest *p*-values (*r*^2^ ≥ 0.2 within 1 Mb, clumped, purple). **a**, Average gain in test *R*^2^ of the gVAMP selection over the two marginal selections. Error bars are 95% confidence intervals over proteins, and the percentages are the relative increase in mean test *R*^2^ compared to the respective marginal selection. On the x-axis of the plot, we report the absolute gain in test *R*^2^. **b, c**, Absolute gain in test *R*^2^ of the gVAMP selection over the two marginal selections, for XGBoost (**b**) and Kumo (**c**). The number of proteins is shown on a logarithmic scale.

**Fig. S5.**
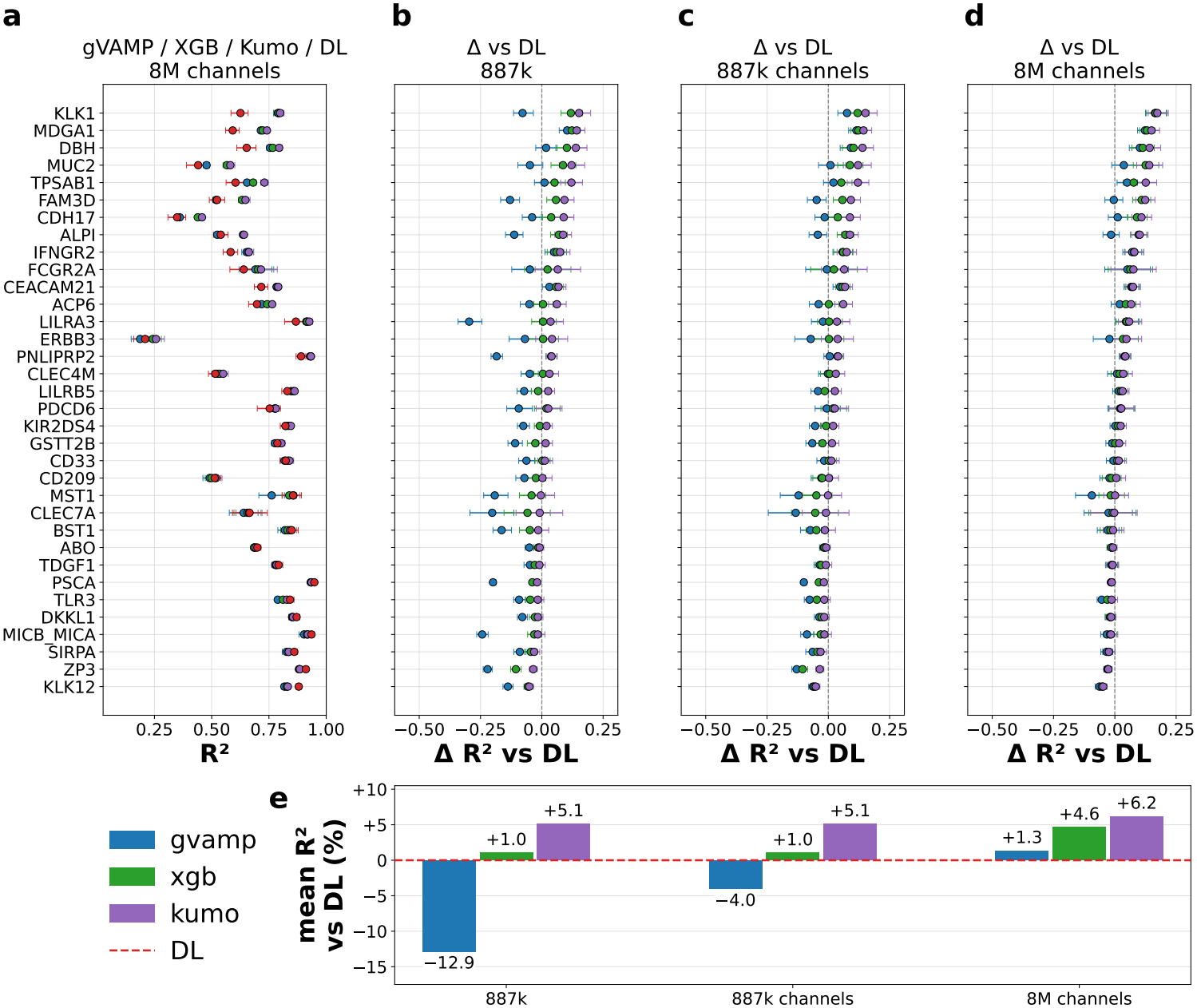
Separating genotype encoding from marker density for the 34 proteins. Same analysis as Fig. 3, with the intermediate setting added in which only the genotype encoding is changed. Stage 1 and the selected regions are identical in all settings, i.e., in the three combinations of marker panel and genotype encoding of **b**–**d**. The variant percentage is chosen on validation data in each of them. **a**, Absolute test *R*^2^ on the dense 8,430,446-SNP panel after one-hot encoding, as in Fig. 3a. **b**, Difference to DL on the reduced 887,060-SNP panel with additive encoding. **c**, Difference to DL on the same SNPs of the reduced panel after one-hot encoding, so that only the encoding differs from **b. d**, Difference to DL after mapping the selected regions to the dense panel with one-hot encoding, so that only the marker density differs from **c. e**, Relative difference in mean test *R*^2^ to the DL approach (dashed line, mean *R*^2^ = 0.708), in percent. The mean test *R*^2^ of gVAMP is 0.617, 0.680 and 0.718 in the three settings: one-hot encoding adds 0.062 and the dense panel a further 0.038. For XGBoost the means are 0.716, 0.716 and 0.741, so that the encoding has no effect, as trees can split the allele dosage at any threshold, while the dense panel adds 0.026. The tabular foundation model receives its 1,024 variants with additive encoding in all settings, so that for this model **b** and **c** differ only in the gVAMP fit that ranks the variants; its means are 0.745, 0.745 and 0.752. Error bars and difference intervals are as in Fig. 3.

**Fig. S6.**
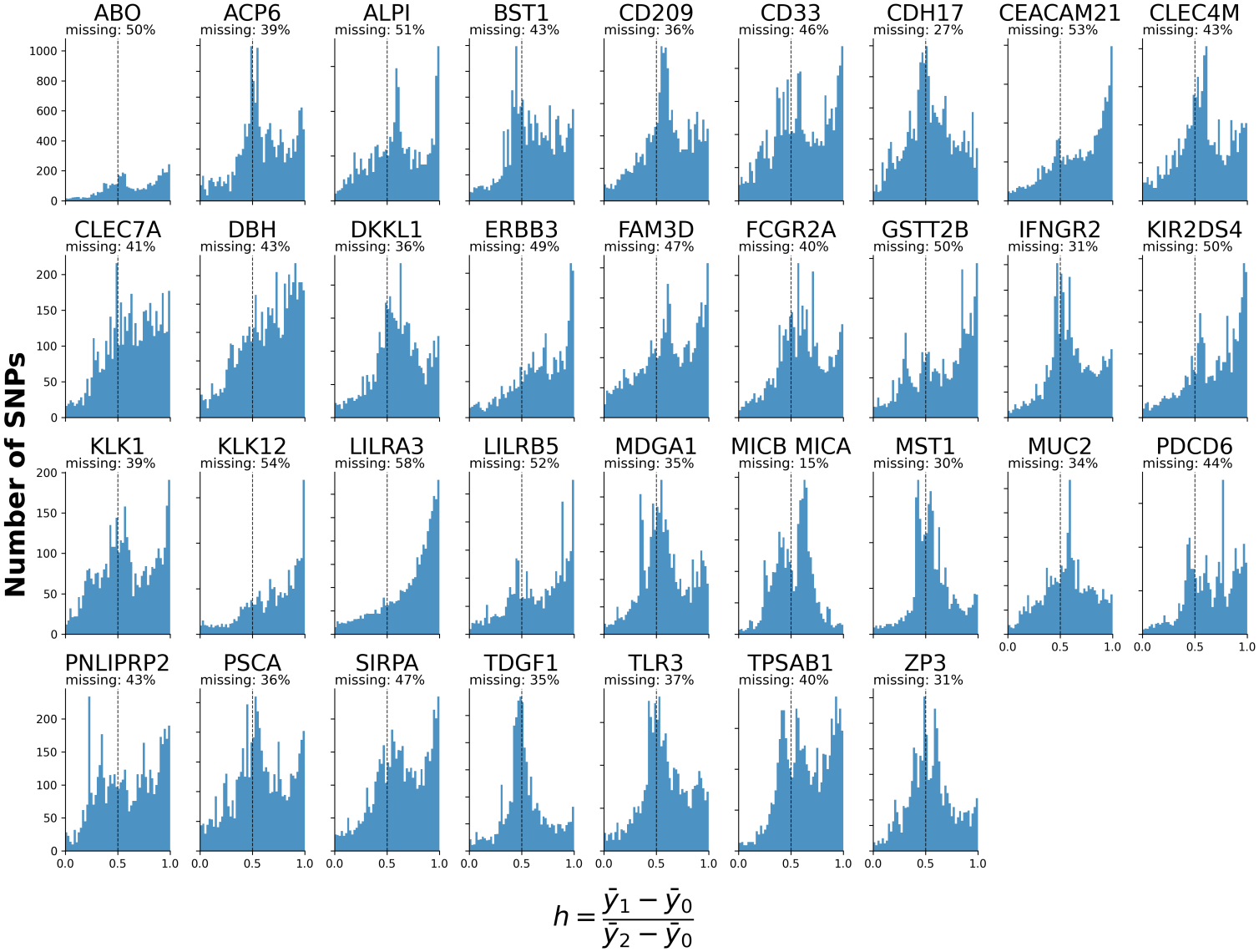
Ratios of mean protein levels across one-hot-encoded genotype classes for 34 proteins. We show the distributions of the ratio *h*, defined as 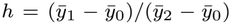, where 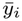 denotes the mean protein level for genotype class *i* ∈ {0, 1, 2}. Values of *h* close to 0 indicate a recessive, close to 0.5 an additive, and close to 1 a dominant effect. The means are computed over all 39,125 participants for the SNPs selected in the first split. We also report the percentage of SNPs that are not shown (missing), because one genotype class has no carriers or *h* lies outside [0, 1].

**Fig. S7.**
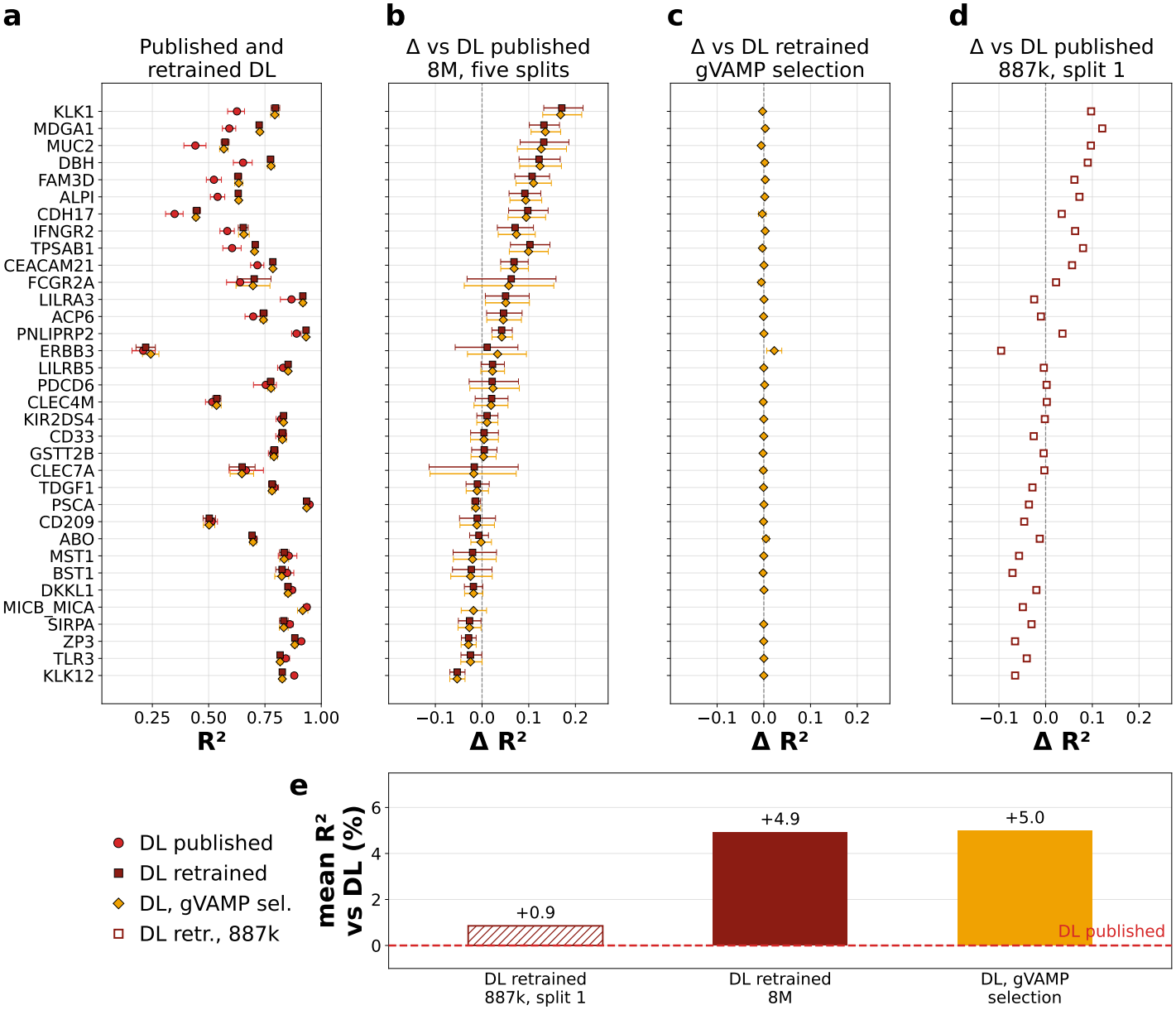
Retraining the deep-learning method on our data. For the 34 proteins, we retrain the DL method of [38] on our five train–validation–test splits. *DL published* (red): the values reported in [38]. *DL retrained* (dark red squares): the method with its own variant selection on the dense 8,430,446-variant panel, using an association threshold of *p <* 10^*−*4^ or *p <* 10^*−*5^ chosen on validation data for each protein and split (for 19 of the 165 fits only one of the two thresholds finishes), and ten models per fit. *DL, gVAMP sel*. (orange diamonds): the same network without its own selection, trained on the 1,024 dense-panel variants ranked highest by the Stage 2 gVAMP fit, i.e., the variants that are passed to Kumo (three models per fit, chosen on validation data: on the first split, three and ten models give mean validation *R*^2^ of 0.739 for both and mean test *R*^2^ of 0.7396 and 0.7402 over the 33 proteins for which the ten-model run finishes). **a**, Test *R*^2^. **b**, Difference to the published values. Retraining on the dense panel raises the mean test *R*^2^ from 0.702 to 0.736, with a higher value for 21 of 33 proteins. **c**, Difference between the two retrained versions on identical splits. Replacing the method’s own selection by the 1,024 gVAMP-ranked variants changes the mean test *R*^2^ by +0.0004, and the interval excludes zero for three proteins (one above, two below). **d**, The method retrained with its own selection on the reduced 887,060-variant panel (open squares; first split only, hence no interval), shown as difference to the published values (mean +0.004 over 34 proteins). **e**, Relative difference in mean test *R*^2^ to the published values (dashed line, mean *R*^2^ = 0.702), in percent, over the 33 proteins for which every version is available; the mean test *R*^2^ is 0.708 for the method retrained on the reduced panel, 0.736 for the method retrained on the dense panel and 0.737 with the gVAMP-ranked variants. With its own selection, the method does not finish for *MICB* /*MICA* within 10 hours on 24 CPUs, as about 35,000 variants of the MHC region pass the association filter; comparisons involving this version therefore use 33 proteins. Error bars are 95% *t*-intervals over the five splits. Differences between the two retrained versions are paired by split, whereas differences to the published values use the independence approximation described in Methods.

**Fig. S8.**
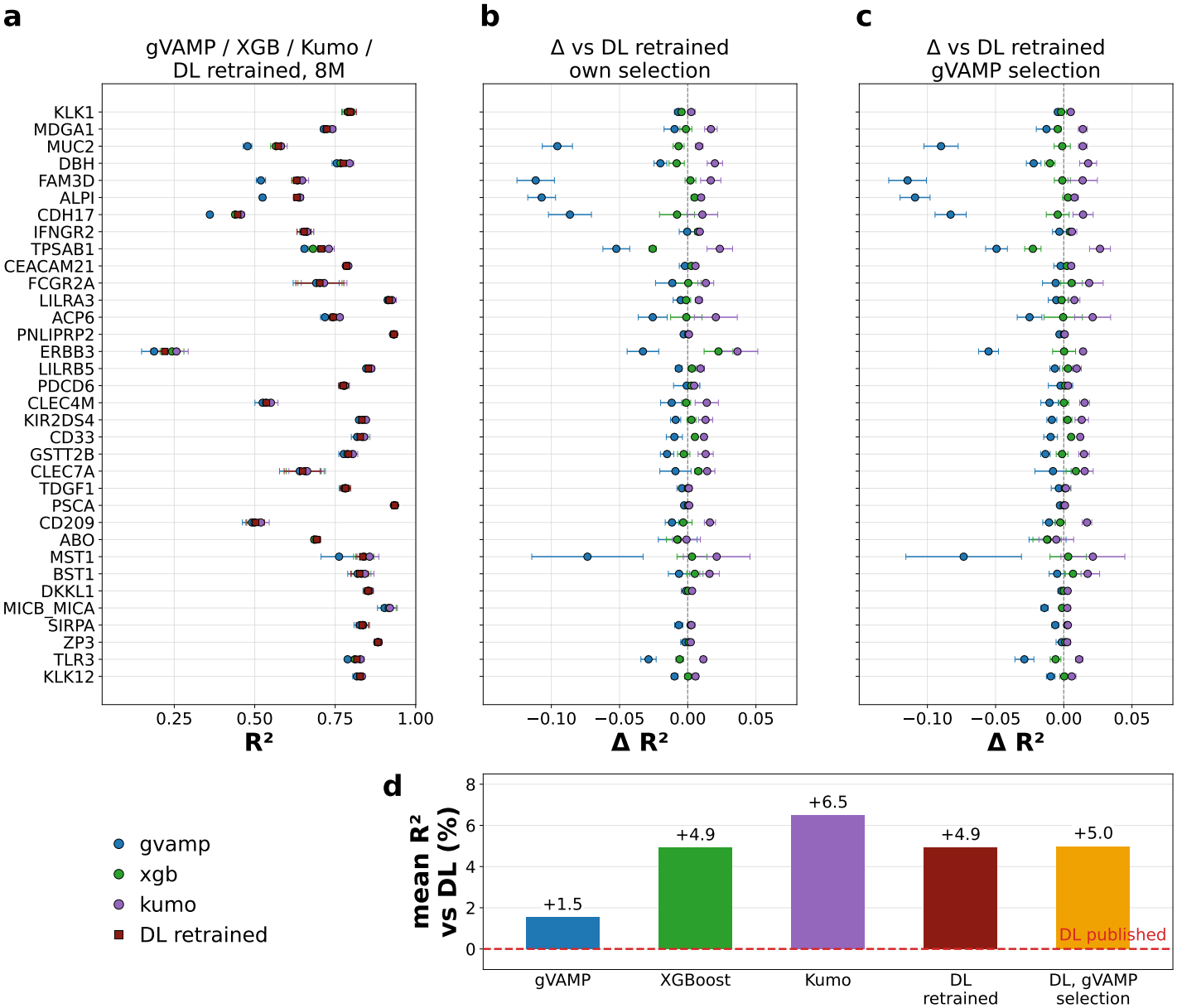
gVAMP, XGBoost and Kumo against the deep-learning method retrained on the same data. All models use the dense panel and the five splits of Fig. 3. **a**, Test *R*^2^ of gVAMP (blue), XGBoost (green), Kumo (purple) and the DL method of [38] retrained with its own variant selection (dark red squares; Supplementary Fig. S7). **b**, Difference to the DL method retrained with its own selection, paired by split (33 proteins). On average, gVAMP is 0.024 below, XGBoost is level (−0.0001) and Kumo is 0.011 above; Kumo is higher for 32 proteins, with an interval above zero for 28 and below zero for none. **c**, Difference to the DL method trained on the 1,024 gVAMP-ranked variants, paired by split (34 proteins). These are the variants given to Kumo, so that both models receive the same variants: Kumo is 0.010 above on average and higher for 33 proteins (interval above zero for 31), while gVAMP is 0.024 below and XGBoost 0.001 below. **d**, Relative difference in mean test *R*^2^ to the published DL values (dashed line, mean *R*^2^ = 0.702), in percent, over the 33 proteins for which every model is available; the mean test *R*^2^ is 0.712 for gVAMP, 0.736 for XGBoost, 0.747 for Kumo, 0.736 for the retrained DL method and 0.737 for the DL method on the gVAMP-ranked variants. Error bars are 95% *t*-intervals over the five splits, computed on the split-wise differences in **b** and **c**.

**Fig. S9.**
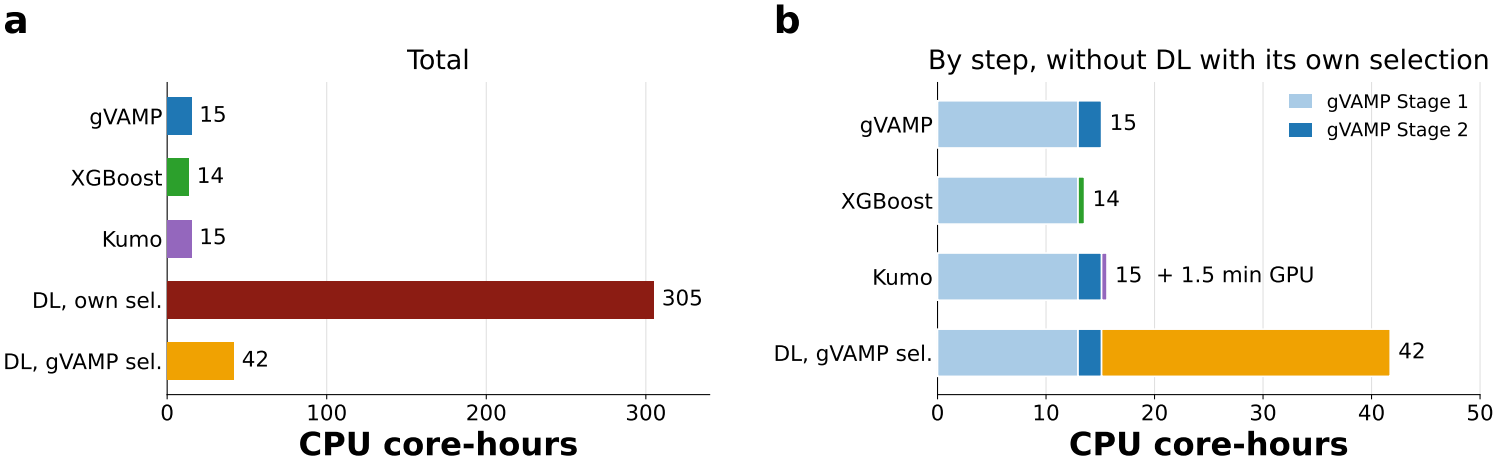
Compute time of the refitted deep-learning approach and of the learners run on the gVAMP selection. **a**, CPU-hours per protein and split (reserved CPUs multiplied by elapsed time) for gVAMP, XGBoost, Kumo, the DL approach refitted with its own variant selection and the DL approach refitted on the 1,024 variants ranked highest by gVAMP. The latter averages three networks instead of ten, which accounts for part of its lower compute cost. **b**, The same on an enlarged scale for the four approaches that start from the gVAMP selection, split by step: the Stage 1 gVAMP run with region selection (light blue), the Stage 2 gVAMP run (blue), which XGBoost does not need, and each method’s own fit. The tabular foundation model additionally needs about 1.5 minutes on one GPU (purple, not to scale). The accuracy of the same models is shown in Supplementary Fig. S8d.

**Fig. S10.**
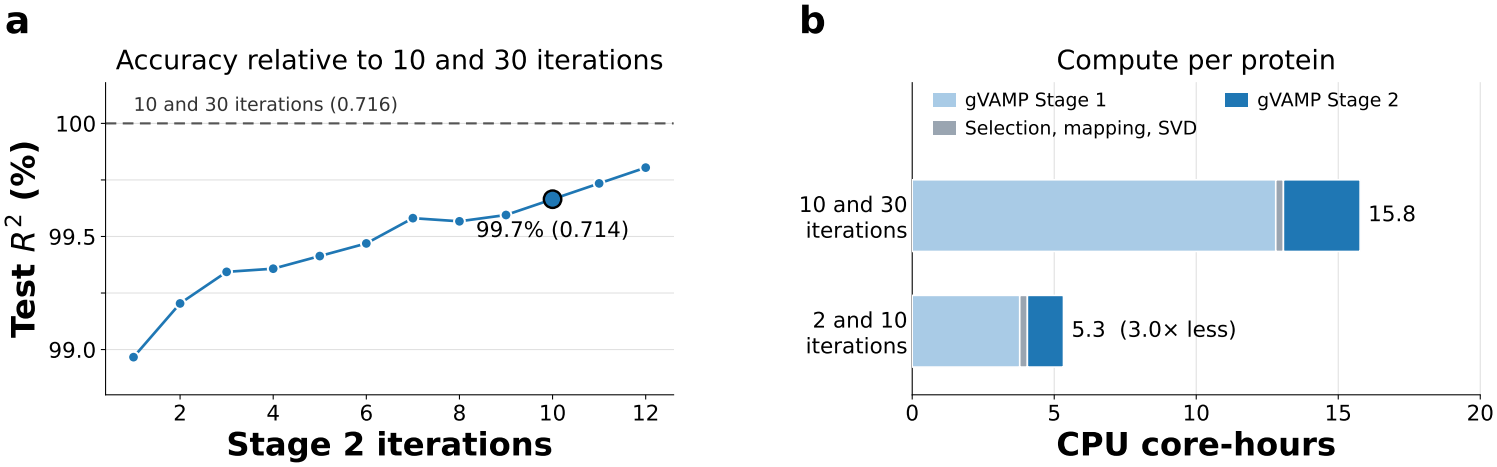
gVAMP with fewer iterations. **a**, Mean test *R*^2^ over the 34 proteins in the first split with 2 iterations in Stage 1 and 1 to 12 iterations in Stage 2, relative to the pipeline with 10 and 30 iterations used throughout (dashed line). Stage 2 is run for 30 iterations and evaluated after each one. **b**, CPU-hours per protein by step for 10 and 30 iterations and for 2 and 10 iterations (medians over the 34 proteins, whose Stage 2 fits take 2.7 CPU-hours with 30 iterations).

**Fig. S11.**
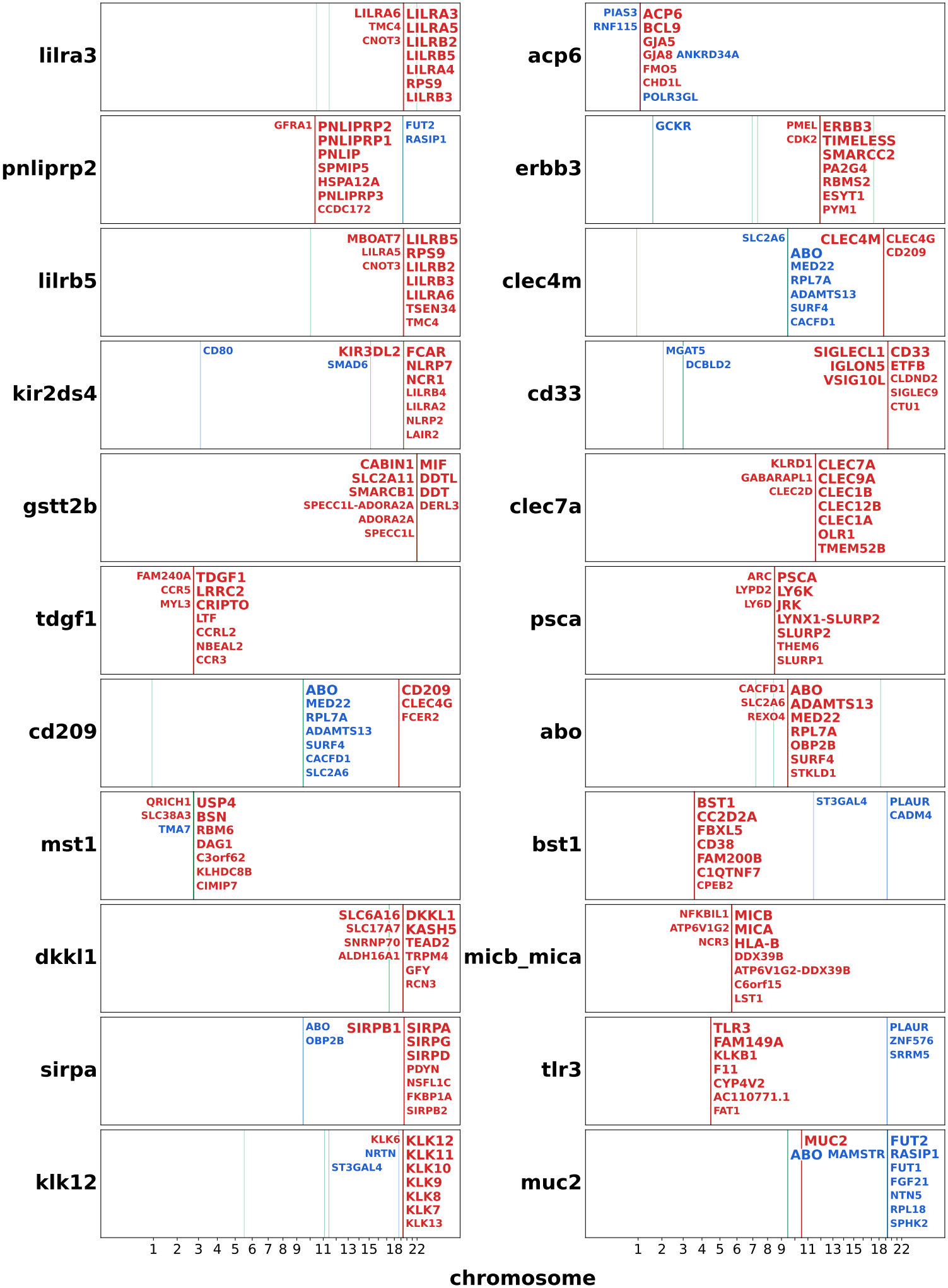
Genome-wide selected-region profiles for the remaining 22 proteins of the 34 protein panel. Chromosomes are shown on the x-axis. Vertical lines correspond to selected regions; red labels indicate cis coding regions, blue labels trans coding regions, and green lines intergenic regions.

**Fig. S12.**
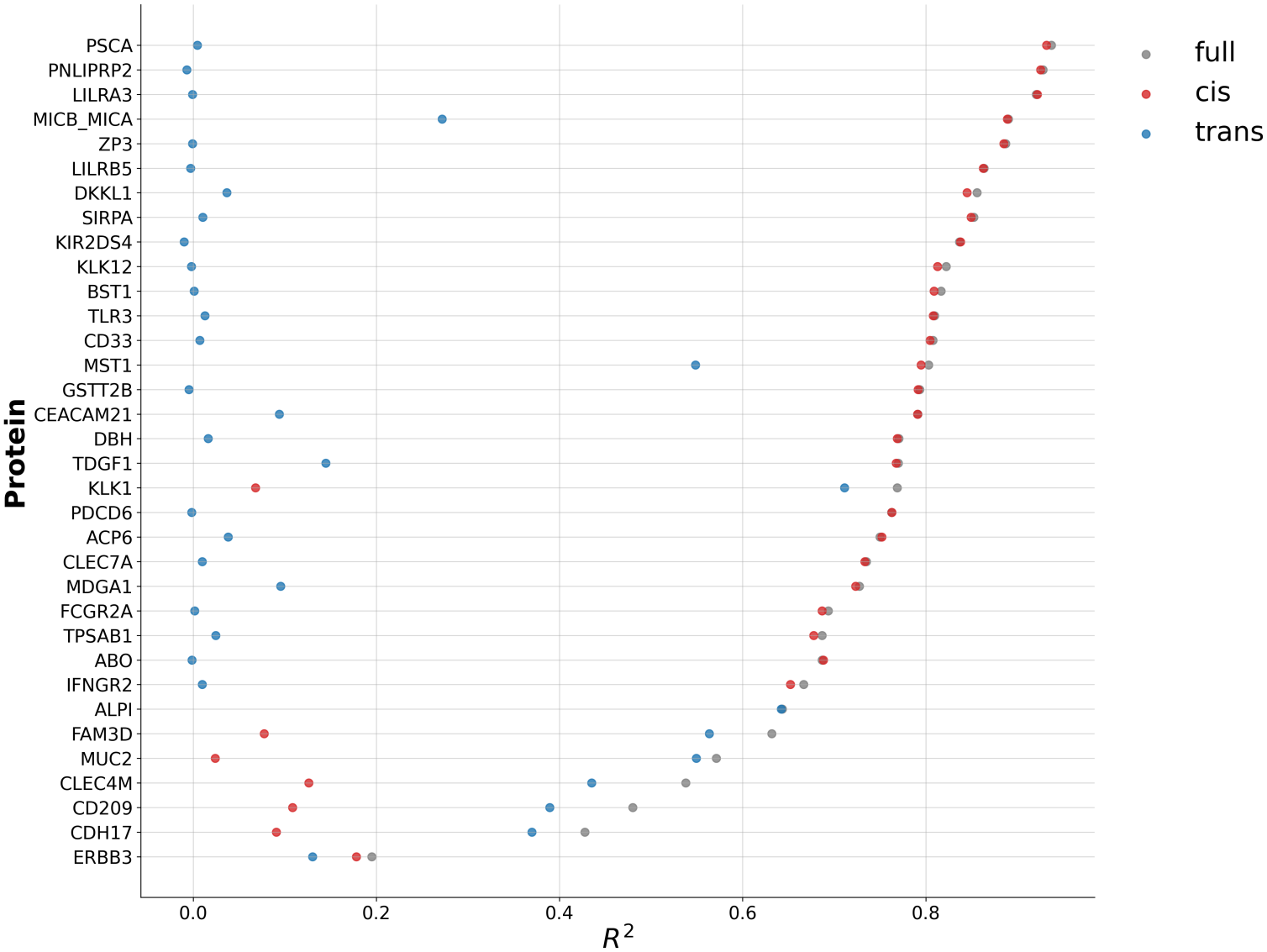
Prediction performance using selected cis and trans regions. For the 34 protein panel, we partition the regions selected by gVAMP into cis and trans regions and train XGBoost models independently on each set. We compare the overall prediction performance using all selected regions (gray) with models trained using only cis (red) or only trans (blue) regions. We define the cis region as spanning 1 Mb upstream and downstream of the transcription start site of the corresponding protein-coding gene, with all remaining regions classified as trans. No cis-only model is shown for *ALPI*, as none of its selected regions lies in the cis window.

**Fig. S13.**
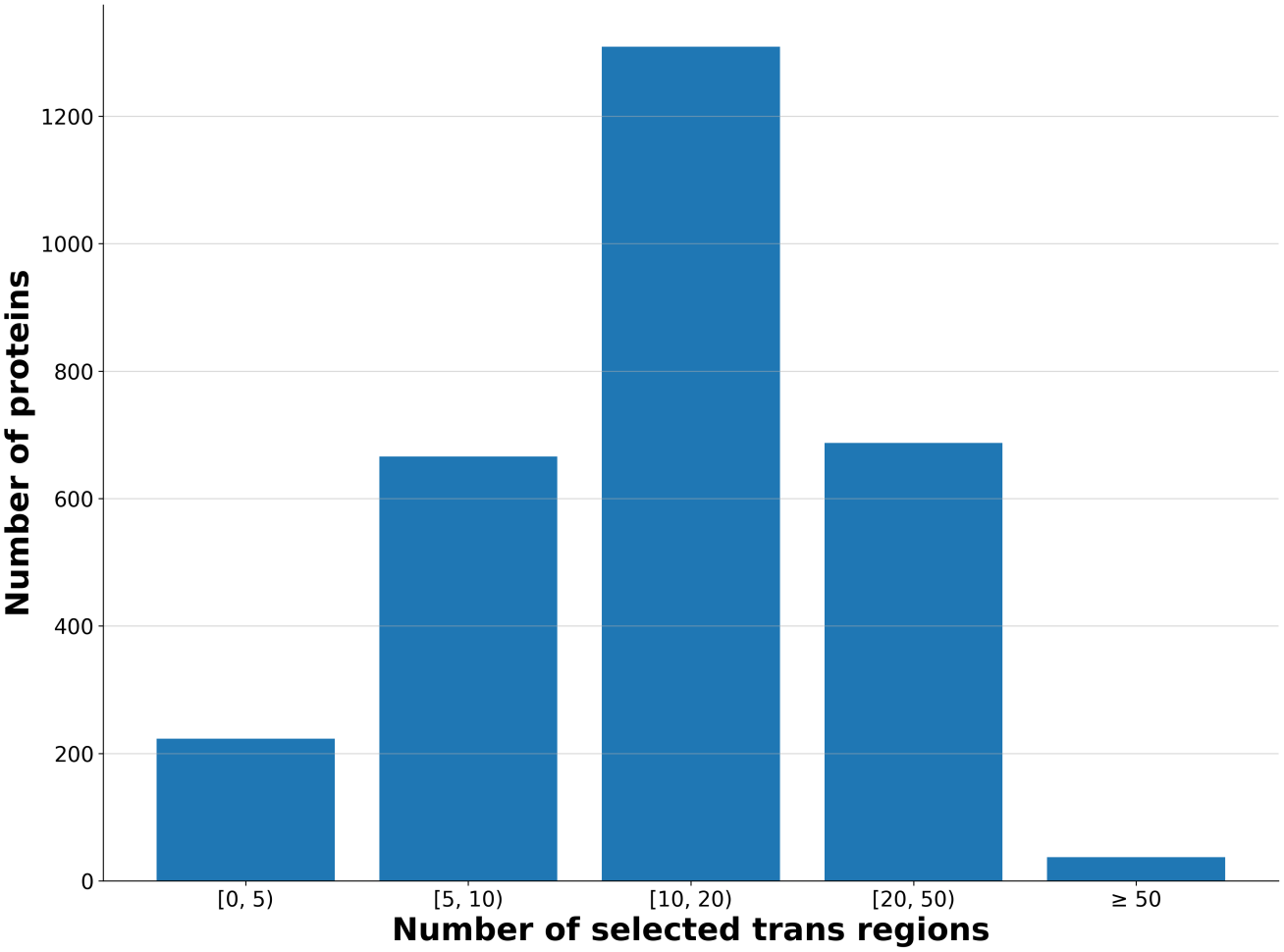
Number of selected trans regions. We plot the distribution of the number of selected trans regions per protein by grouping proteins into bins. We define a trans region as any genomic region located more than 1 Mb upstream or downstream of the corresponding transcription start site.

**Fig. S14.**
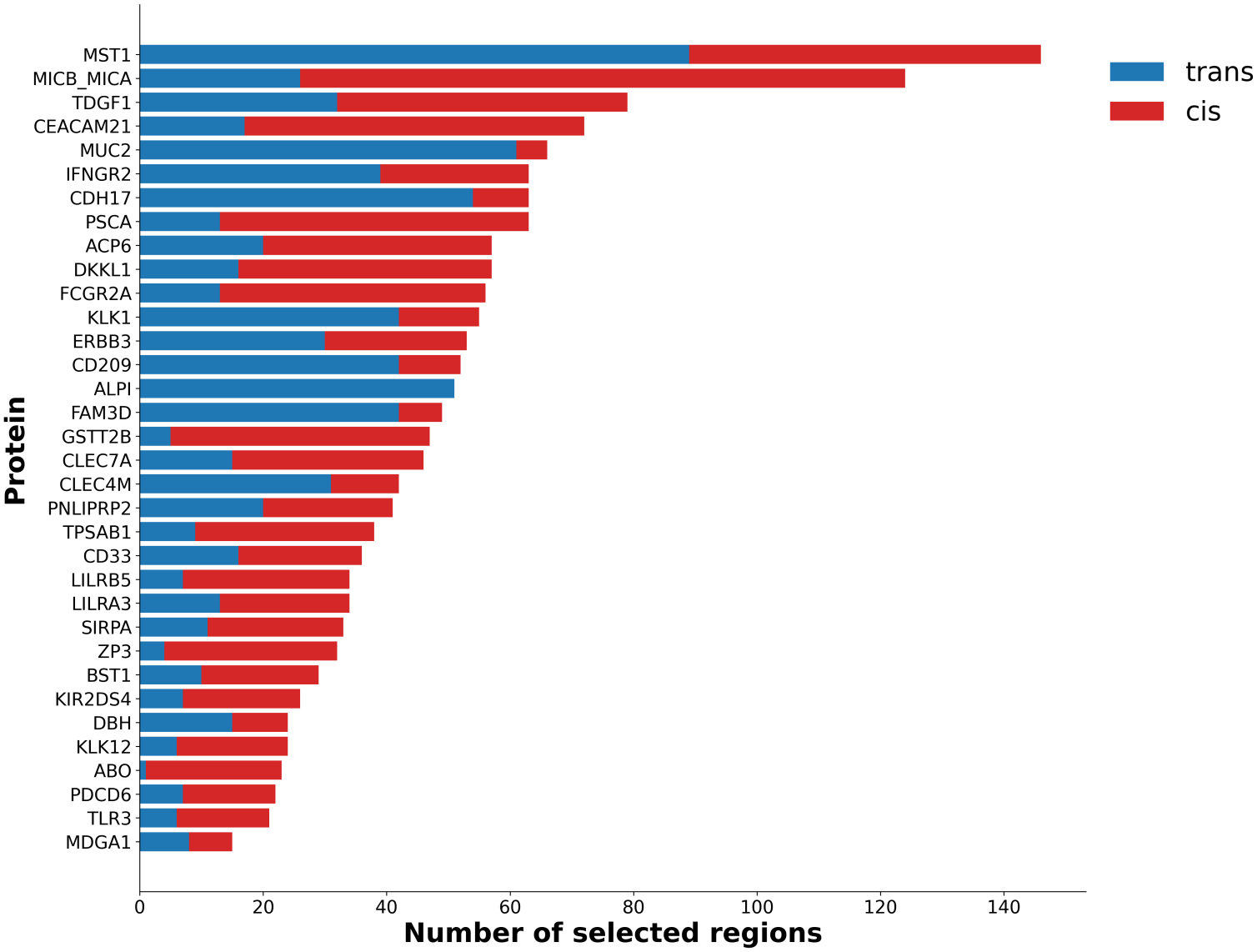
Number of selected cis and trans regions. For 34 proteins, we plot the total number of cis (red) and trans (blue) regions selected by gVAMP. We define the cis region as extending up to 1 Mb from the transcription start site of the corresponding protein-coding gene; all remaining regions are classified as trans. For *ALPI*, none of the selected regions lies in the cis window.

**Fig. S15.**
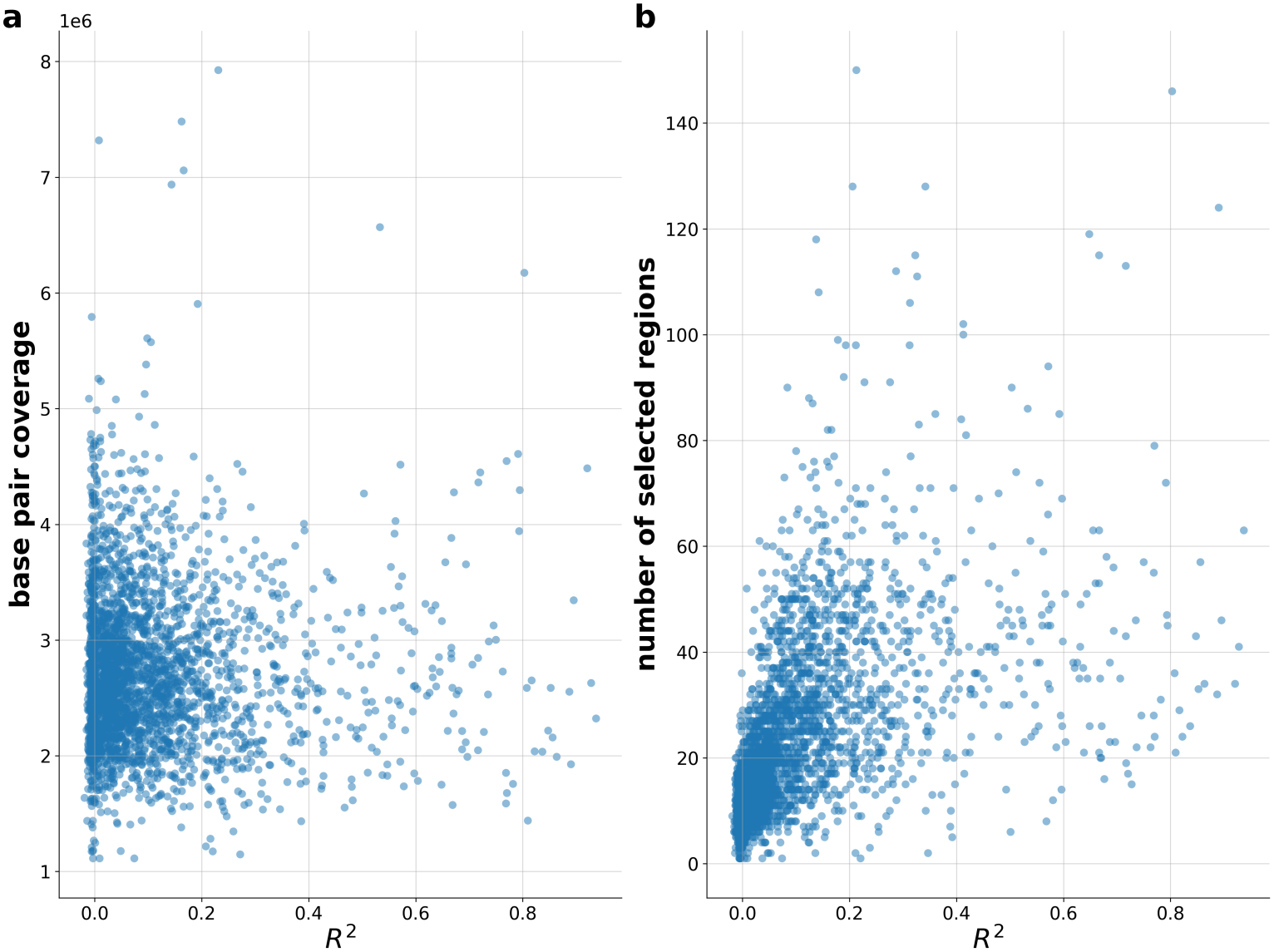
Relationship between selected regions and prediction *R*^2^. We plot the out-of-sample prediction *R*^2^ of XGBoost against the total base-pair coverage of the selected regions (**a**) and the number of selected regions (**b**), both for the 0.1% variant percentage. The Pearson correlation between the number of selected regions and prediction *R*^2^ is 0.53.

**Fig. S16.**
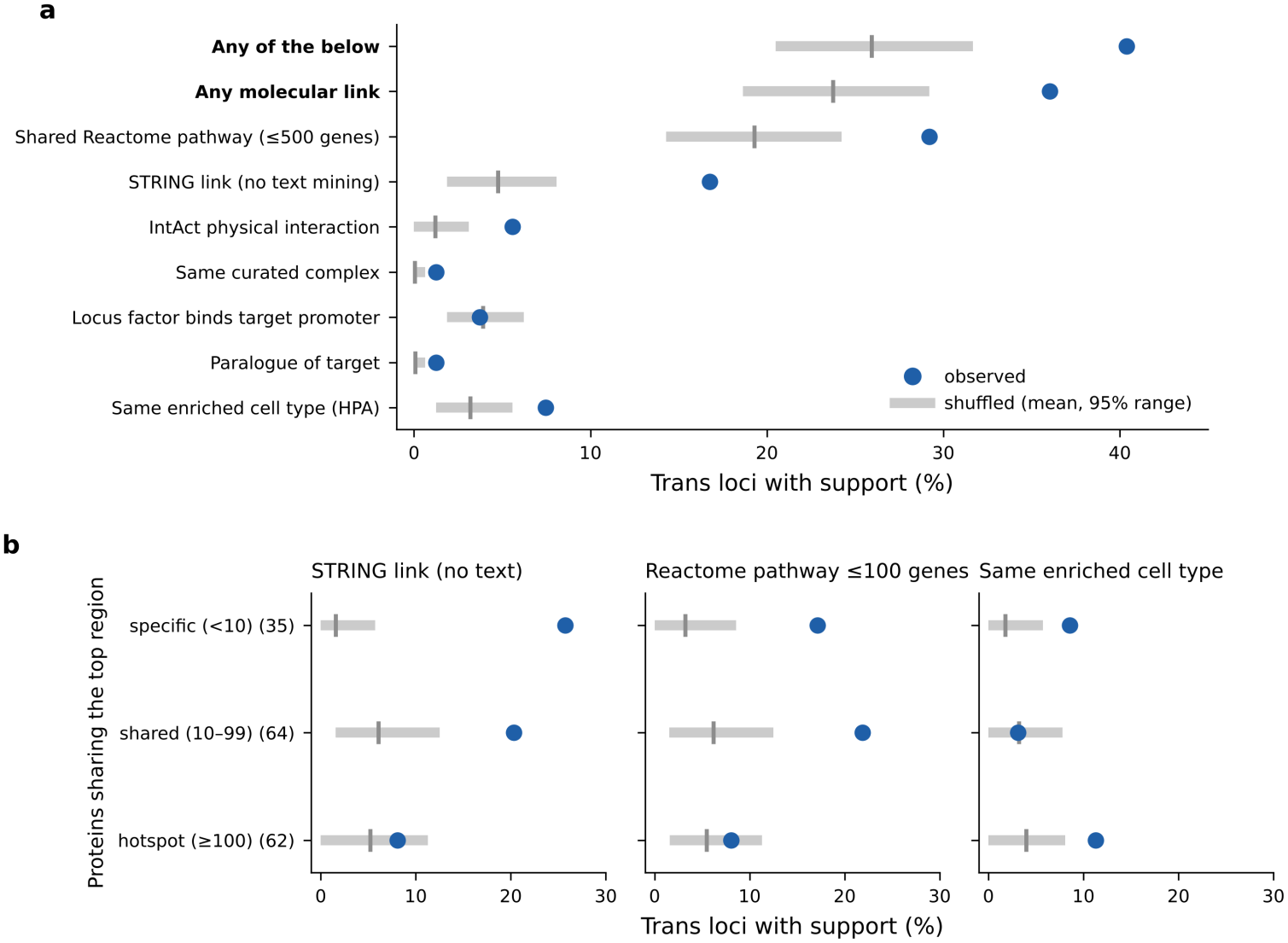
Overlap of trans genetic effects selected by gVAMP with protein interaction, network and protein atlas databases. **a**, Share of the 161 trans protein–locus pairs supported by each kind of evidence (blue) and the same share after shuffling proteins across loci 10,000 times (gray tick: mean; band: 2.5–97.5 percentile). “Any of the below” combines every row; “Any molecular link” excludes paralogues and cell type. **b**, Three kinds of evidence split by how many of the 2,922 proteins share the locus’s top region (n loci in brackets). Panel a: Known biology supports 40% of trans loci, 1.6× the shuffled baseline. Panel b: network and pathway links mark protein-specific and shared loci; a shared cell type marks hotspots. Reactome release 98, STRING 12.0, IntAct (MI ≥ 0.45), Complex Portal (curated complexes only), UniBind Robust and ENCODE ChIP clusters (score ≥ 600) within 1 kb of the protein’s TSS, Ensembl paralogues (≥ 40% identity), Human Protein Atlas single-cell data (both genes “cell type enriched” or “group enriched” in the same cell type).

**Fig. S17.**
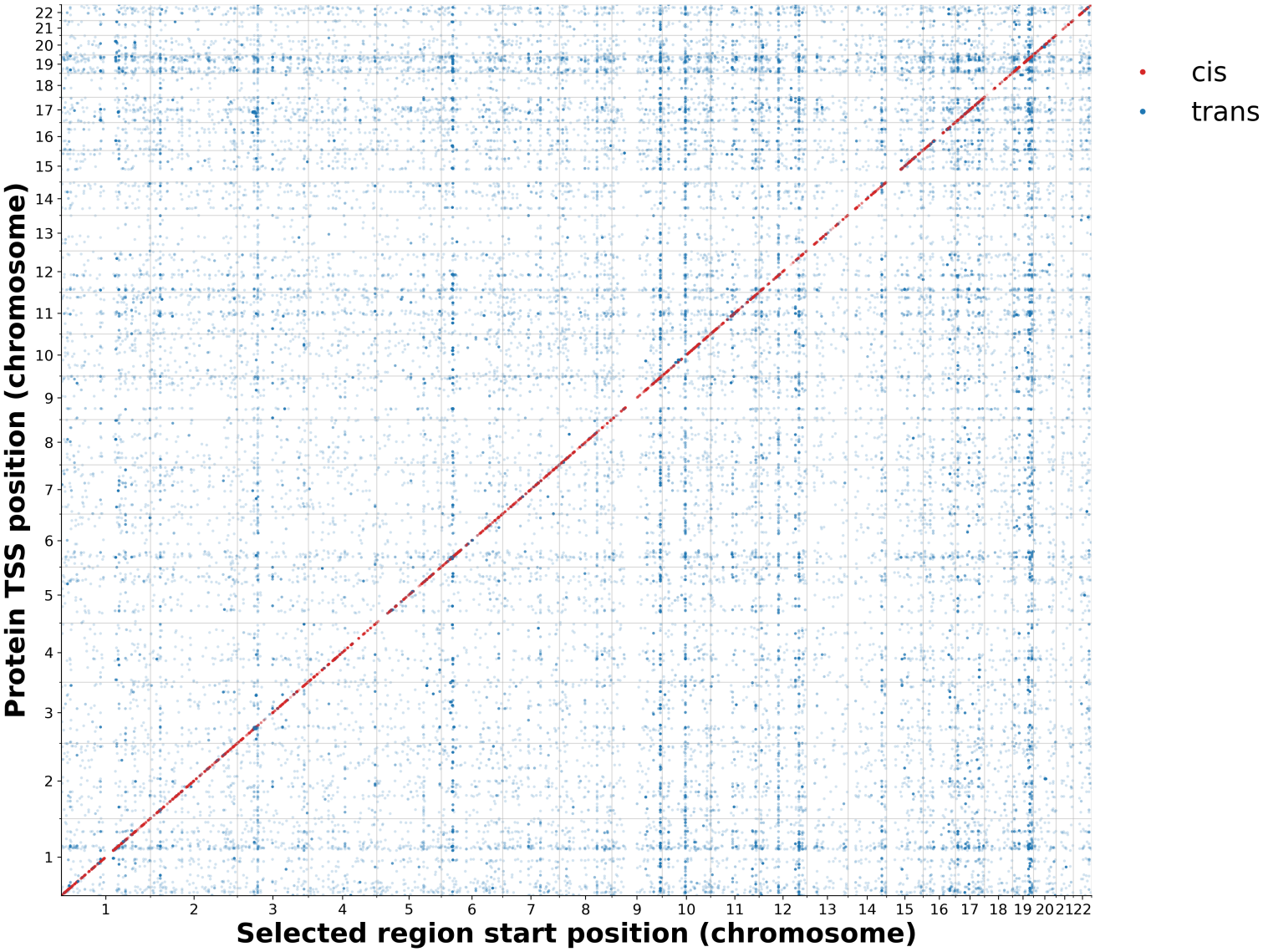
Protein-coding gene positions and regions selected by gVAMP across the proteomic panel. The three proteins with the largest numbers of selected trans regions are *LRPAP1, LILRB4* and *FABP9*. The red dots denotes the cis window used in the analysis. *KIR2DL2* is not shown, as its gene is absent from the GRCh37 assembly.

### Supplementary tables

**Table S1.**
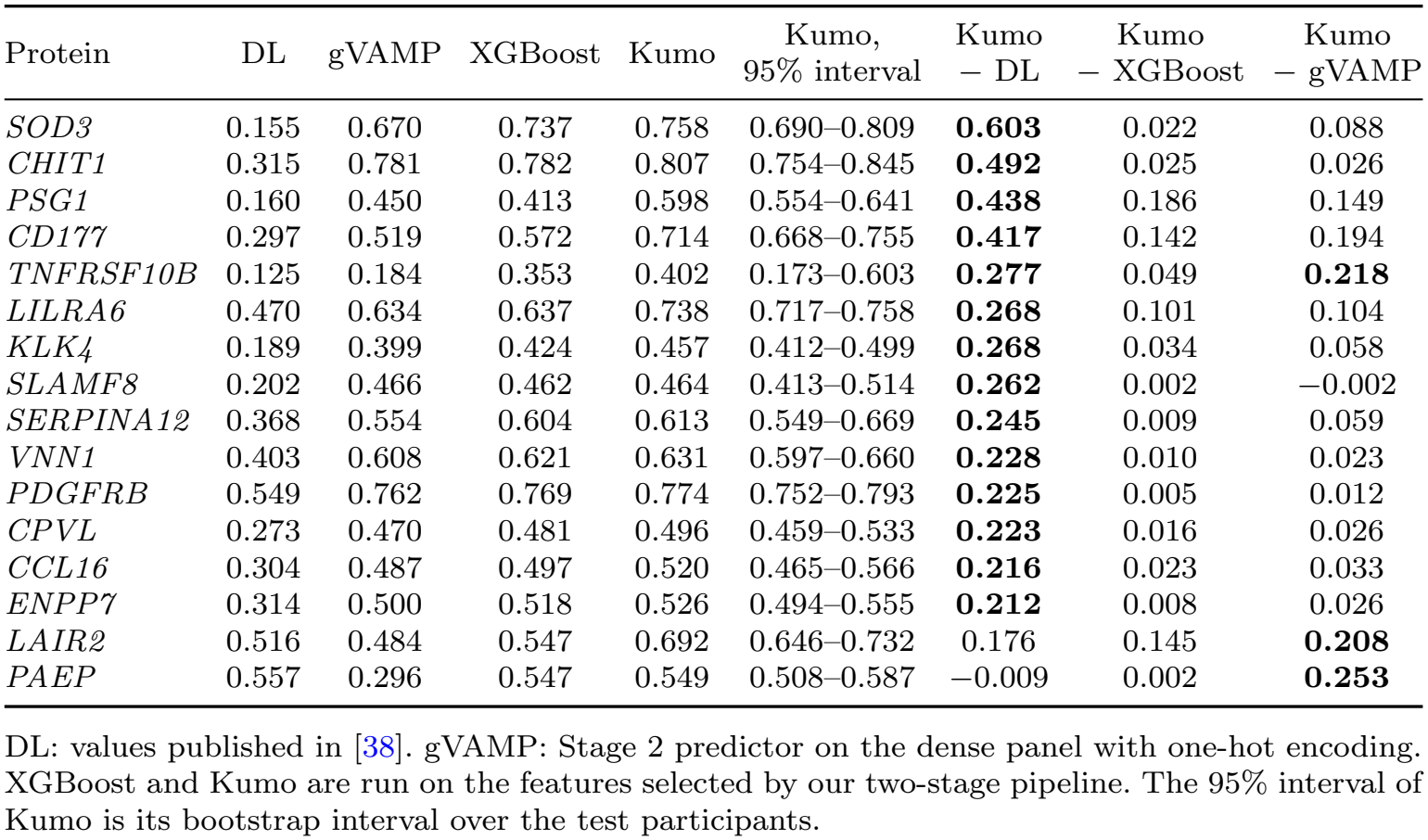
Proteins for which the tabular foundation model improves test *R*^2^ by more than 0.2. Test *R*^2^ on the first split for the 16 of the 2,922 proteins for which the tabular foundation model (Kumo) exceeds another method by more than 0.2: the published DL estimate of [38] for 14 proteins, gVAMP for three and XGBoost for none. Differences above 0.2 are in bold; proteins are ordered by the difference to DL.

| Protein | DL | gVAMP | XGBoost | Kumo | Kumo,<br>95% interval | Kumo<br>− DL | Kumo<br>− XGBoost | Kumo<br>− gVAMP |
|---|---|---|---|---|---|---|---|---|
| *SOD3* | 0.155 | 0.670 | 0.737 | 0.758 | 0.690–0.809 | **0.603** | 0.022 | 0.088 |
| *CHIT1* | 0.315 | 0.781 | 0.782 | 0.807 | 0.754–0.845 | **0.492** | 0.025 | 0.026 |
| *PSG1* | 0.160 | 0.450 | 0.413 | 0.598 | 0.554–0.641 | **0.438** | 0.186 | 0.149 |
| *CD177* | 0.297 | 0.519 | 0.572 | 0.714 | 0.668–0.755 | **0.417** | 0.142 | 0.194 |
| *TNFRSF10B* | 0.125 | 0.184 | 0.353 | 0.402 | 0.173–0.603 | **0.277** | 0.049 | **0.218** |
| *LILRA6* | 0.470 | 0.634 | 0.637 | 0.738 | 0.717–0.758 | **0.268** | 0.101 | 0.104 |
| *KLK4* | 0.189 | 0.399 | 0.424 | 0.457 | 0.412–0.499 | **0.268** | 0.034 | 0.058 |
| *SLAMF8* | 0.202 | 0.466 | 0.462 | 0.464 | 0.413–0.514 | **0.262** | 0.002 | −0.002 |
| *SERPINA12* | 0.368 | 0.554 | 0.604 | 0.613 | 0.549–0.669 | **0.245** | 0.009 | 0.059 |
| *VNN1* | 0.403 | 0.608 | 0.621 | 0.631 | 0.597–0.660 | **0.228** | 0.010 | 0.023 |
| *PDGFRB* | 0.549 | 0.762 | 0.769 | 0.774 | 0.752–0.793 | **0.225** | 0.005 | 0.012 |
| *CPVL* | 0.273 | 0.470 | 0.481 | 0.496 | 0.459–0.533 | **0.223** | 0.016 | 0.026 |
| *CCL16* | 0.304 | 0.487 | 0.497 | 0.520 | 0.465–0.566 | **0.216** | 0.023 | 0.033 |
| *ENPP7* | 0.314 | 0.500 | 0.518 | 0.526 | 0.494–0.555 | **0.212** | 0.008 | 0.026 |
| *LAIR2* | 0.516 | 0.484 | 0.547 | 0.692 | 0.646–0.732 | 0.176 | 0.145 | **0.208** |
| *PAEP* | 0.557 | 0.296 | 0.547 | 0.549 | 0.508–0.587 | −0.009 | 0.002 | **0.253** |

DL: values published in [38]. gVAMP: Stage 2 predictor on the dense panel with one-hot encoding. XGBoost and Kumo are run on the features selected by our two-stage pipeline. The 95% interval of Kumo is its bootstrap interval over the test participants.

## Notes

### Competing Interest Statement

The authors have declared no competing interest.

